# Distinct cardiac influences on visual and somatosensory detection in humans

**DOI:** 10.64898/2026.12.22.775806

**Authors:** Ege Kingir, Lioba Enk, Büşra Çilburunoğlu, Caspar M. Schwiedrzik, Arno Villringer, Melanie Wilke

## Abstract

The brain continuously processes signals from the heart and from the outside world, which are proposed to compete for shared resources. However, whether cardiac signals interfere with perception similarly across sensory modalities remains unclear. Here, we simultaneously measured electroencephalography (EEG), electrocardiography (ECG), and respiration in young adults (N = 36) performing near-threshold visual and somatosensory detection tasks. Somatosensory but not visual detection was lower during systole than diastole, with corresponding modulation of the somatosensory Late Positivity. Beyond cardiac phase, stronger anticipatory cardiac deceleration was associated with better somatosensory detection, whereas higher trial-wise heart rate was linked to visual detection, likely through co-fluctuations with pupil size observed in an independent dataset. Pre-stimulus Heartbeat Evoked Potentials were not associated with detection in either modality. We show that distinct cardiac correlates are associated with somatosensory and visual detection, potentially involving anticipatory reduction of interoceptive interference and fluctuations in pupil-linked arousal, respectively.

## Introduction

The physiological state of the body is continuously communicated to the brain through ascending neural pathways ^1^. Visceral afferent signals from the heart and lungs reach interoceptive relay nuclei in the brainstem, such as the nucleus tractus solitarius ^2^, which in turn project to other subcortical and cortical regions involved in autonomic and interoceptive processing, including the thalamus and the insular, cingulate, and somatosensory cortices ^3–5^. This processing of internal bodily signals, or interoception, occurs simultaneously with the processing of information from the external environment, or exteroception ^2^. Consequently, interoceptive and exteroceptive demands may compete for cortical resources ^6,7^.

Baroreceptors, stretch receptors in the aorta and carotid sinuses, constitute an interoceptive channel periodically interacting with exteroception ^2^. Arterial pressure and baroreceptor firing rise during systole and decline during diastole. Afferent cardiac signals during systole may transiently suppress cortical excitability and sensory processing ^7,8^. Accordingly, diastole favors certain perceptual and cognitive functions such as memory for words, affective processing and multisensory integration ^6,9,10^. Meanwhile, systole is associated with more saccades during active visual search ^11^, higher primary motor cortex excitability ^12^, and better performance in certain motor tasks such as response inhibition upon a stop signal ^7,13^. These observations have contributed to a broader ‘baroreceptor hypothesis’, suggesting that the relatively quiet diastolic period favors passive perceptual processes, whereas systole facilitates active searching, attention, and action ^7,14,15^.

Psychophysical task designs probing cardiac phase effects make use of brief, near-threshold stimuli detected (or discriminated) on approximately half of trials, presented at different cardiac phases. Somatosensory detection and discrimination performance has consistently been reported to be higher in diastole ^16–19^. However, reports on cardiac phase effects on visual perception have been mixed, with some studies reporting an effect in the form of reduced systolic interference by distractor stimuli on the processing of target stimuli ^20,21^, but others finding no effect ^22–25^. This contrast also raises the possibility of modality-dependent cardiac influences, such as pulse-wave-related cutaneous mechanoreceptor activation interfering specifically with somatosensory perception ^18,26^.

Findings on respiratory phase-related modulation of perception are similarly inconsistent across sensory modalities, with studies reporting facilitated visual perception during inhalation and somatosensory perception during exhalation ^18,27,28^. These findings motivate within-subject comparisons across sensory modalities to gain a better understanding of how cardiac and respiratory phases influence perception.

Body-brain interactions may additionally shape perception through physiological fluctuations unfolding over the course of individual trials, beyond the instantaneous cardiac and respiratory phases at stimulus onset. A prominent physiological response during stimulus anticipation is Anticipatory Cardiac Deceleration (ACD): heart rate progressively decreases over the course of a few cardiac cycles while awaiting an upcoming event and accelerates after stimulus presentation ^7,29^. A functional connection between ACD and cardiac phase effects on perception has been proposed ^7,30^. Under this account, parasympathetically mediated cardiac slowing reduces the frequency of potentially interfering heartbeat-related events during exteroception. Once perceptual demands are met, parasympathetic withdrawal permits cardiac acceleration. Importantly, comparing visual and somatosensory modalities provides an opportunity to test whether the behavioral relevance of ACD depends on the extent to which cardiac afferents interfere with sensory processing. If ACD reduces interference by heartbeat-locked interoceptive afferents, greater ACD should be more strongly associated with perceptual performance in the modality where the interference is greater ^7,18^.

Cardiac phase at stimulus onset may not only interfere with stimulus detection itself, but also affect the cortical responses to these stimuli, and these interactions may also differ between sensory modalities. For instance, a recent study using a visual discrimination task reported cardiac– and respiratory-phase modulation of the early occipital P1 and Visual Awareness Negativity (VAN) components ^23^, which have been associated with initial sensory processing of the stimulus and proposed as early correlates of conscious perception ^31^. This modulation by cardiac phase, however, did not have a corresponding effect on discrimination performance ^23^. Conversely, previous studies have reported systolic suppression of somatosensory detection and discrimination performance alongside reduced amplitudes of the P300 component over the somatosensory cortex ^16,17^. P300 and Late Positivity (LP), a related Event-Related Potential (ERP) component at the centroparietal electrodes peaking slightly later than the P300 ^32^, are commonly observed across sensory modalities and likely reflect a combination of cortical responses related to perceptual awareness and post-perceptual processes such as perceptual reports and metacognitive evaluation ^32,33^. However, it remains unclear whether the same cardiac phases are associated with stimulus detection and these detection-related cortical responses, and whether this relationship differs across sensory modalities.

Another methodological issue concerns the varying approaches used across studies to define systolic and diastolic windows of the cardiac cycle ^34^. The so-called ‘Physiological’ approach defines systole from the R-peak to the end of the T-wave, whereas the so-called ‘Estimated-Latency’ approach shifts the systolic window to account for the presumed delay in baroreceptor signaling to the brain or the pulse wave arrival at peripheral organs. The two approaches may therefore capture the influences of cardiac signals transmitted through pathways with different latencies. However, inconsistent systolic and diastolic window boundaries across studies may contribute to discrepancies in the findings mentioned above ^34^. Analyses that preserve cardiac phase as a continuous circular variable further complement systole vs. diastole comparisons, despite having their own disadvantage of being insensitive to physiological events delineating systolic and diastolic phases. Although already applied to cardiorespiratory effects on behavior ^18,35^, corresponding analyses on ERP time courses could also reveal previously undetected relationships at the level of stimulus-evoked cortical responses. Here, we used continuous phase values to investigate cardiac and respiratory influences on stimulus detection and evoked potentials in visual and somatosensory modalities.

Cortical processing of cardiac signals provides another potential mechanism linking bodily state with perception. Heartbeat Evoked Potentials (HEPs), obtained by averaging electrophysiological activity time-locked to individual heartbeats, are thought to index cortical cardiac processing ^36,37^. Pre-stimulus HEPs have been associated with subsequent stimulus detection, but in opposite directions in visual and somatosensory modalities. Park et al. ^24^ reported higher pre-stimulus HEPs before detected vs. undetected visual stimuli. In contrast, Al et al. ^16^ found larger pre-stimulus HEP amplitudes before undetected than detected somatosensory stimuli over contralateral somatosensory and central electrodes. Whether these opposing associations reflect modality-specific interactions between cortical cardiac processing and sensory perception remains unclear.

Here, we aimed to determine which cardiorespiratory influences on near-threshold perception generalize across sensory modalities and which are modality-specific by directly comparing visual and somatosensory detection within the same participants. Using synchronized EEG, ECG, and respiratory recordings, we examined body-brain interactions and their relationship to behavior and cortical signals across two complementary timescales, focusing on cardiorespiratory phase at stimulus onset and on cardiac dynamics during the periods preceding and following stimulation. Our findings reveal modality-specific effects, including a correspondence between cardiac phase modulation of somatosensory perception and its late neural correlate, and distinct relationships of anticipatory cardiac deceleration and heart rate with somatosensory and visual detection. Across both modalities, successful detection was followed by greater cardiac acceleration, whereas no significant associations emerged between pre-stimulus HEP amplitudes and detection.

## Results

### Detection and Confidence Responses

Participants (N = 36, age range: 19-31 years, 19F/17M) performed a near-threshold stimulus detection task in the visual and somatosensory modalities (**Figure 1**). They detected the visual stimulus in 53.1 ± 6.7% and the somatosensory stimulus in 52.0 ± 7.5% (mean ± SD) of all stimulus-present trials, with no significant difference between modalities (t(35) = 0.78, p = 0.439, d_z_ = 0.130, BF_10_ = 0.238). Confidence levels, on the other hand, were higher in the somatosensory than in the visual modality (66.7 ± 13.2% vs. 63.3 ± 14.5% (mean ± SD); t(35) = −2.70, p = 0.011, d_z_ = −0.450, BF_10_ = 3.99).

**Figure 1:**
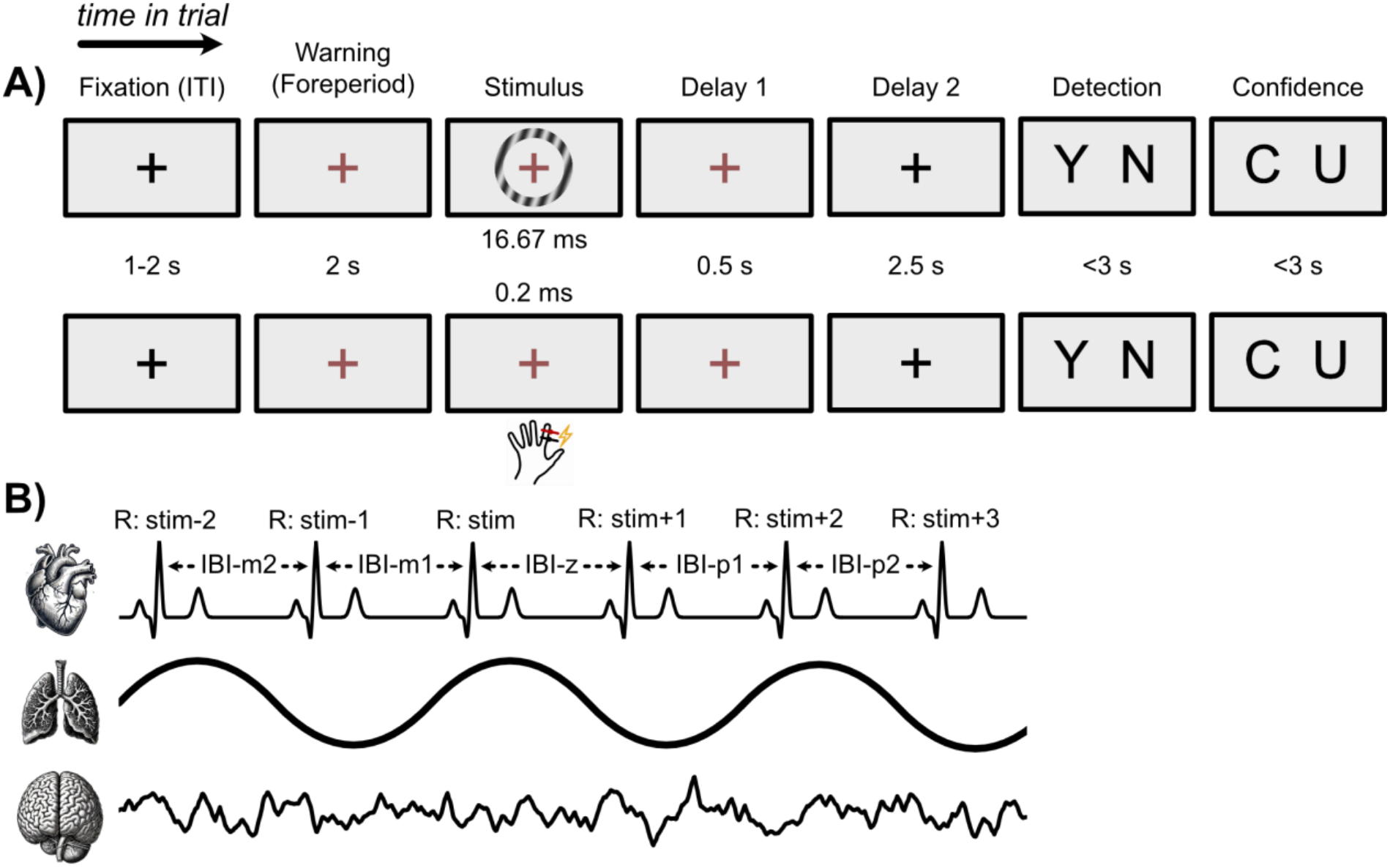
Behavioral paradigm and physiological recordings. **A)** Trial sequence in the visual (top row) and the somatosensory (bottom row) near-threshold stimulus detection tasks. Rectangles represent the computer screen in front of the participant, and the display time of each trial step is shown in between the two rows of rectangles. Each trial started with a brief fixation (similar to intertrial intervals; ITI) and pre-stimulus warning period (foreperiod), followed by the target stimulus onset. The target stimulus was an annular grating flashed briefly on the screen in the visual task, and an electrical pulse to the left index finger in the somatosensory task. After a delay, participants reported whether they saw or felt the target stimulus (button presses corresponding to ‘Yes: Y’ or ‘No: N’), and their confidence level regarding the detection report (button presses corresponding to ‘Confident: C’ or ‘Unconfident: U’). Response-option positions (Y/N, left/right) were randomized trial-by-trial and counterbalanced within each block. Participants were given a maximum of 3 seconds to answer each question. An experimental session consisted of 6 blocks per day (3 visual and 3 somatosensory blocks), each of which included 50 trials (10 stimulus-absent and 40 stimulus-present). Each participant performed two experimental sessions on two separate days. **B)** ECG (top), respiration signals (middle), and EEG (bottom) were simultaneously recorded during all experiment blocks. For the analyses of heart rate dynamics around stimulus onset, R-peaks are labeled according to their timing with respect to the stimulus onset. The last R-peak before the stimulus is denoted as ‘R: stim’, one R-peak before that as ‘R: stim−1’, and the first R-peak after the stimulus as ‘R: stim+1’. Interbeat intervals (IBI) are also labeled with a similar structure: while the R-R interval containing the stimulus onset is denoted as ‘IBI-zero (IBI-z)’, the IBI before that is denoted as ‘IBI-minus 1 (IBI-m1)’, the one after IBI-z as ‘IBI-plus 1 (IBI-p1)’, and so on.

Due to the relatively low number of stimulus-absent trials and the high number of subjects with zero false alarms in each cardiac phase category (**Supplementary Table 1, Methods – Behavioral Parameters**), hit rate (or ‘detection rate’, the proportion of stimulus-present trials with a ‘Yes’ response) and confidence were used as the main behavioral measures here, while the overall sensitivity (d’) and criterion (c) values are reported descriptively (**Supplementary Table 2**).

### Cardiac Phase Affects Somatosensory but not Visual Detection

We first assessed whether stimulus detection differed between systole and diastole using the Physiological and Estimated-Latency-based definitions. In the visual modality, hit rates did not differ significantly between systole and diastole under either the Physiological (t(35) = −1.46, pFDR = 0.152, d_z_ = −0.244, BF₁₀ = 0.475; **Figure 2A**) or the Estimated-Latency approach (t(35) = −0.48, pFDR = 0.629, d_z_ = −0.081, BF₁₀ = 0.200; **Figure 2B**). Somatosensory hit rates were significantly higher during diastole than systole according to both the Physiological (t(35) = −2.71, pFDR = 0.020, d_z_ = −0.453, BF₁₀ = 4.17; **Figure 2A**) and the Estimated-Latency approach (t(35) = −3.74, pFDR < 0.001, d_z_ = −0.623, BF₁₀ = 45.66; **Figure 2B**). The Cardiac Phase * Modality interaction was significant only with the Estimated-Latency approach (Estimated-Latency: F(1, 35) = 8.23, p = 0.007, η_p_^2^ = 0.190; Physiological: F(1, 35) = 1.18, p = 0.285, η_p_^2^ = 0.033; **Figure 2B**).

**Figure 2:**
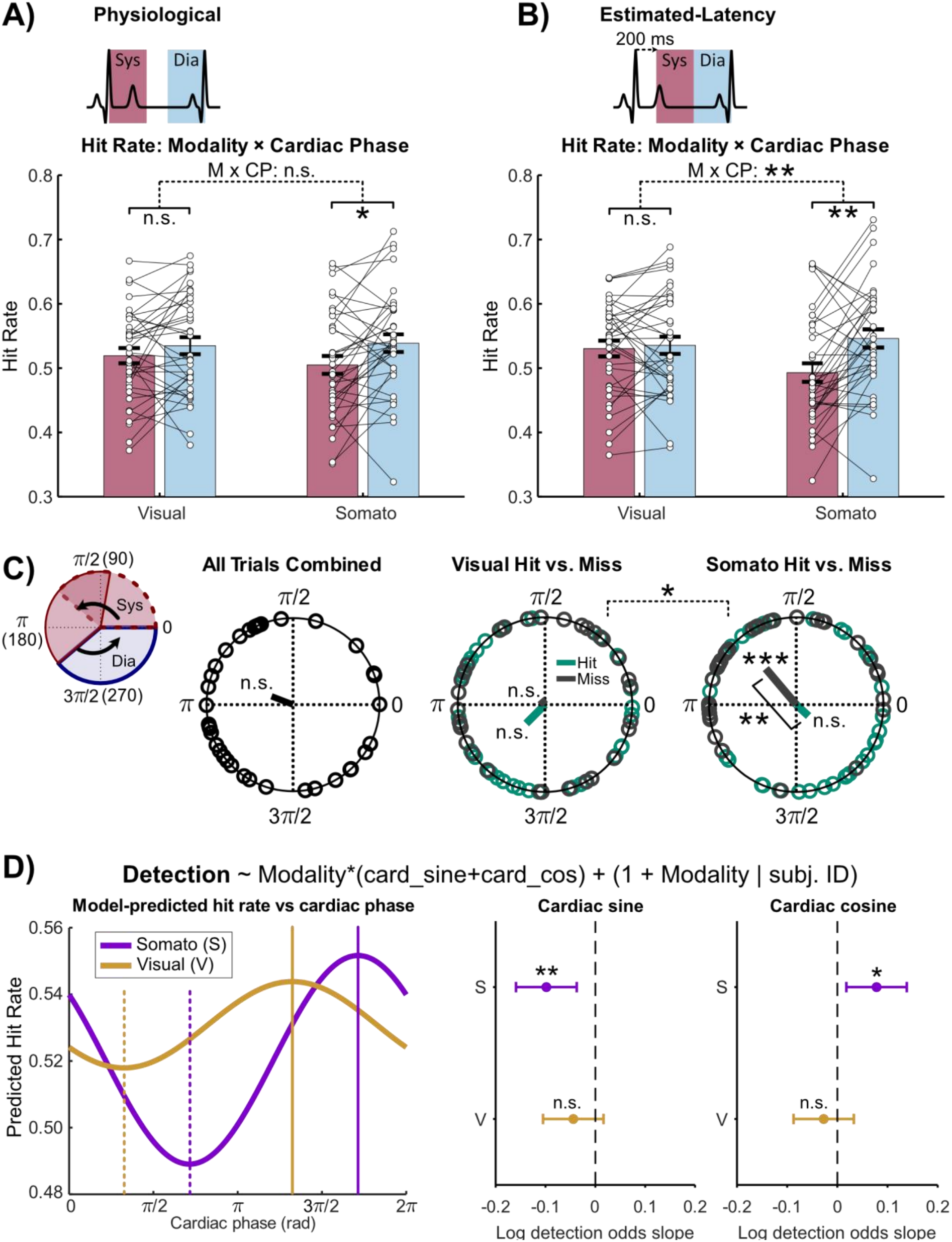
Cardiac phase differentially modulates visual and somatosensory stimulus detection. **A)** Hit rates in systole (Sys) and diastole (Dia) with phase-binning according to the Physiological approach (systole: R-peak to T-offset; diastole: window of the same length as systole, but ending at the next R-peak). **B)** Corresponding analysis using the Estimated-Latency approach (systole window is delayed by 200 ms, whereas diastole definition is kept the same). Error bars denote mean ± SEM. Asterisks above the dashed lines correspond to the Modality * Cardiac Phase interaction (M x CP) effect on Hit Rate. **C)** Cardiac phase alignment to stimulus onset when all trials from both modalities are combined (left), in visual Hit and Miss trials (middle), and in somatosensory Hit and Miss trials (right). The cardiac phase vectors in Hit vs. Miss trials differed significantly only in the somatosensory modality, and the Hit vs. Miss differences themselves differed significantly between the modalities (dashed line). The left-most illustration represents the cardiac phase windows that approximately correspond to Physiological-systole (Sys; dashed red lines), Estimated-Latency systole (solid red lines), and diastole (Dia; blue lines). **D)** GLMEM-predicted hit rate as a function of cardiac phase at stimulus onset (left, full lines: preferred phases, dashed lines: anti-preferred phases; somatosensory vs. visual preferred phases: 308.5 vs. 238.4°, anti-preferred phases: 128.5 vs. 58.4°). Modality-specific log-odds slopes for cardiac sine and cosine (right). (n.s., p > 0.05; * p < 0.05; ** p < 0.01; *** p < 0.001).

Confidence did not differ between systole and diastole with either cardiac phase definition (**Supplementary Figure 1A, B**). Confidence levels only showed a Modality * Cardiac Phase * Detection interaction in a three-way repeated measures ANOVA. The two-way interaction between Cardiac Phase and Detection was significant only in the somatosensory modality, with higher confidence for Hit trials in diastole than in systole using the Estimated-Latency approach (**Supplementary Figure 1C, D**).

As expected, cardiac phases at stimulus onset were uniformly distributed across the cardiac cycle when all trials from both modalities were combined (Circular Rayleigh’s test; N = 36, R = 0.253, z = 2.30, p = 0.100, BF_10_ = 0.703; **Figure 2C, left**). In the visual modality, cardiac phases only showed a non-significant trend towards an early diastolic phase in Hit trials (N = 36, R = 0.313, z = 3.53, pFDR = 0.056, BF_10_ = 1.39), and were uniformly distributed in Miss trials (N = 36, R = 0.077, z = 0.213, pFDR = 0.810, BF_10_ = 0.224; **Figure 2C, middle**). In contrast, somatosensory Miss trials strongly clustered around a systolic phase (mean = 125.2°, N = 36, R = 0.524, z = 9.87, pFDR = 0.001, BF_10_ = 187.05; **Figure 2C, right**), and the preferred cardiac phase vectors differed between Hit and Miss trials in the somatosensory (Paired-sample Hotelling’s test; F(2, 34) = 6.90, p = 0.003, η_p_^2^ = 0.289), but not in the visual modality (F(2, 34) = 1.78, p = 0.184, η_p_^2^ = 0.095), and the Hit vs. Miss difference varied significantly between modalities (F(2, 34) = 4.46, p = 0.019, η_p_^2^ = 0.208).

Finally, stimulus detection was modeled using the sine and cosine components of cardiac phase in a binomial Generalized Linear Mixed-Effects Model (GLMEM). The sine component had a main effect on stimulus detection (p = 0.001, detailed statistics are presented in **Table 1**), with predicted hit rates peaking in the second half of the cardiac cycle for both modalities (**Figure 2D, left**). However, two-sided Wald’s tests for the modality-specific log-odds slopes revealed that both cardiac sine (β = −0.098, z = −3.16, pFDR = 0.006) and cosine (β = 0.078, z = 2.54, pFDR = 0.022) were significantly associated with somatosensory detection, whereas neither coefficient reached significance for visual detection (sine: β = −0.044, z = −1.43, pFDR = 0.204; cosine: β = −0.027, z = −0.89, pFDR = 0.374; **Figure 2D, right**). The interaction between the cosine component and sensory modality was also significant (p = 0.015, **Table 1**). Adding the Modality * Cardiac Phase interaction terms significantly improved the explanatory power of the model, assessed by a Log-Likelihood Ratio test (p = 0.025, **Table 1**).

**Table 1:** Generalized linear mixed-effects model examining the association between cardiac phase at stimulus onset and stimulus detection across visual and somatosensory modalities. Cardiac phase was represented by its sine and cosine components, with their interactions with sensory modality included as fixed effects in the full formula. Modality was effect-coded (somatosensory = −0.5; visual = +0.5). Main effects were computed while keeping the effect code for modality at zero. The dependent variable was stimulus detection (Hit = 1; Miss = 0). Participant-specific random intercepts and modality slopes were included.

| **Full Formula: Detection ~** Modality **\*** (cardiac sine + cardiac cosine) + (1 + Modality \| Subj. ID) |  |  |  |  |  |
| **Predictor** | **β** | **SE** | **tStat** | **p** | **95% CI** |
|---|---|---|---|---|---|
| Modality | 0.042 | 0.057 | 0.731 | 0.464 | [−0.070, 0.154] |
| cardiac sine | −0.071 | 0.022 | −3.25 | 0.001 | [−0.114, −0.028] |
| cardiac cos | 0.025 | 0.022 | 1.17 | 0.241 | [−0.017, 0.068] |
| Modality * sine | 0.054 | 0.044 | 1.23 | 0.218 | [−0.032, 0.140] |
| Modality * cos | −0.105 | 0.043 | −2.43 | 0.015 | [−0.190, −0.020] |
| **Reduced Formula: Detection ~** Modality **+** (cardiac sine + cardiac cosine) + (1 + Modality \| Subj. ID)<br>**Full vs. Reduced LRT:** χ<sup>2</sup>(2) = 7.39, p = 0.025. |  |  |  |  |  |

β: beta coefficient, SE: standard error, tStat: t-statistic, CI: confidence interval, LRT: Log-Likelihood Ratio Test

We also examined whether respiratory phase showed associations with stimulus detection. We found no significant differences in stimulus detection or confidence between inhalation and exhalation in either sensory modality (**Supplementary Figure 2A**), while stimulus onsets strongly clustered around early exhalation in both modalities (**Supplementary Figure 2B**). Continuous phase analyses, on the other hand, suggested a significant effect favoring early exhalation for stimulus detection across modalities, supporting similar respiratory modulation of near-threshold stimulus detection in visual and somatosensory modalities (**Supplementary Figure 2C**, see caption for details).

### Somatosensory Late Positivity is Decreased in Late Systole

We next assessed cardiac phase modulation of early and late detection-related ERP components (Hit-Miss difference waveforms; see **Methods – Detection-Related ERP Analysis** and **Supplementary Figure 3** for Region of Interest (ROI) selection and ERP time courses). Here, we report Estimated-Latency-based results, with Physiological-approach results presented in the Supplementary Information.

No significant temporal clusters indicating systole vs. diastole differences were identified in the ROIs of the early detection-related ERP components in either modality (all temporal cluster-level p-values > 0.05), using either the Estimated-Latency (**Figure 3A, B**) or the Physiological approach (**Supplementary Figure 4A, B**). Similarly, mean ERP amplitudes in the time windows showing significant Hit vs. Miss differences (VAN: 152-328 ms; Somatosensory N140: 116-164 ms; **Supplementary Figure 3A, C**) did not differ between systole and diastole defined by the Estimated-Latency approach (VAN: t(35) = −1.35, p = 0.185, d_z_ = −0.225, BF_10_ = 0.412; N140: t(35) = 1.22, p = 0.229, d_z_ = 0.204, BF_10_ = 0.357).

**Figure 3:**
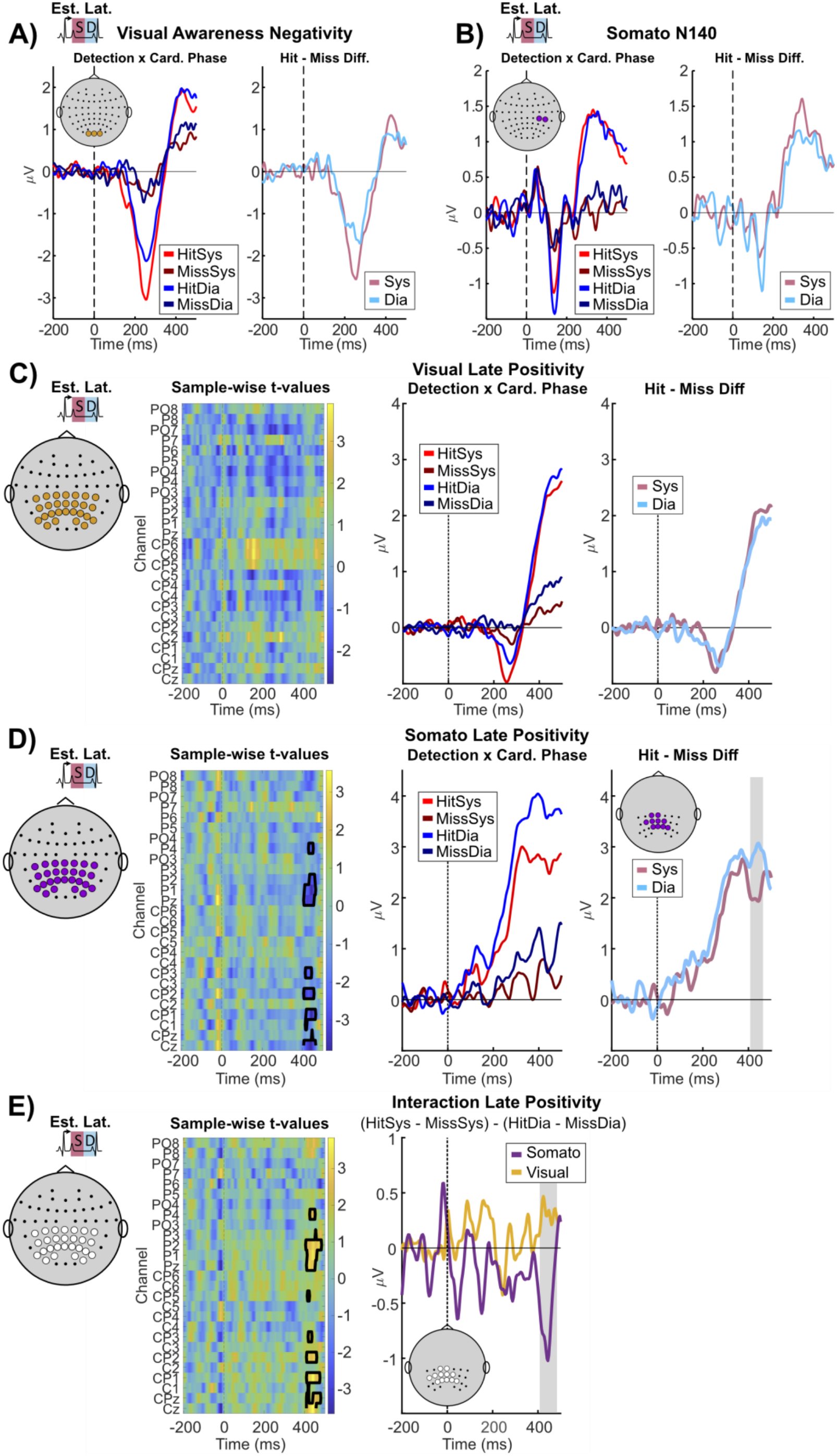
Cardiac phase modulates the somatosensory but not visual Late Positivity, with no modulation of early detection-related ERP components. A-B) ERP time courses for the Visual Awareness Negativity (VAN) and somatosensory N140 components, respectively, according to Estimated-Latency-based cardiac phase bins (all cluster-level p > 0.05). **C-D)** Cardiac phase modulation of the Late Positivity (LP) in the visual and somatosensory modalities, respectively. ERP time courses are averaged across the centroparietal cluster electrodes in **C** (all candidate clusters: p > 0.05) and the significant cluster electrodes in **D** (Cz, C1, CPz, CP1, CP2, CP3, Pz, P1, P2, P4; see outlined cluster on the electrode-time map). (HitSys: Hit-systole, MissSys: Miss-systole, HitDia: Hit-diastole, MissDia: Miss-diastole). **E)** Detection * Cardiac Phase * Modality interaction for LP amplitudes across the centroparietal cluster common to both modalities. Electrode ROIs are indicated on topoplots (gold: visual; purple: somatosensory; white: shared ROI). Statistical results were obtained using temporal **(A-B)** or spatiotemporal **(C-E)** cluster-based permutation tests. Heatmaps display sample-wise t-values, and gray shading indicates significant cluster time windows. All time courses are centered at stimulus onset (time = 0 ms).

Given its broader spatiotemporal distribution across both modalities (**Supplementary Figure 3B, D**). the Late Positivity (LP) was tested with permutation tests on spatiotemporal clusters (**Figure 3C, D**). In the visual modality, Estimated-Latency-based cardiac phase did not significantly affect LP amplitudes (**Figure 3C**; all spatiotemporal cluster-level p-values > 0.05). Average amplitude over the centroparietal ROI from the visual LP time window (340-500 ms, **Supplementary Figure 3B**) also did not differ between systole and diastole (t(35) = 1.19, p = 0.243, d_z_ = 0.198, BF_10_ = 0.343). In contrast, a subwindow of the somatosensory detection-related LP component in a centroparietal cluster was significantly higher in diastole than systole (408-464 ms, t_sum_ = −251.51, p = 0.019; **Figure 3D**). The cluster-averaged systole vs. diastole difference was −1.08 µV (cluster-averaged descriptive effect size; d_z_ = −0.635).

To directly test whether cardiac phase modulation of the detection-related LP differed between modalities, we performed an additional test on the Modality * Detection * Cardiac Phase interaction contrast, which revealed a significant three-way interaction at similar latencies and over a similar set of centroparietal electrodes as in the somatosensory-specific analysis (408-484 ms, t_sum_ = 311.52, p = 0.008; **Figure 3E**). The mean group-level interaction contrast within this cluster was 1.36 µV (cluster-averaged descriptive effect size; d_z_ = 0.709). Meanwhile, LP components were not significantly modulated by cardiac phase with the Physiological approach in any modality (**Supplementary Figure 4C-E**).

Importantly, stimulus timing distributions did not differ between the systole windows of Hit vs. Miss trials and diastole windows of Hit vs. Miss trials, supporting comparable cardiac artifact contributions to the subtracted Hit-Miss ERP waveforms in both systole and diastole (**Supplementary Figure 5**).

### Cardiac Phase Preferences Align for Somatosensory Detection and LP

We analyzed the cardiac phase effect on the somatosensory detection-related LP using a mass univariate linear modeling approach to model single-trial ERP amplitudes as a function of stimulus detection alongside the sine and cosine components of the cardiac phase at stimulus onset (see **Equation 1**, noted also in **Figure 4A**). A significant interaction between detection and cardiac cosine, but not sine, emerged within a spatiotemporal LP cluster (cluster-level p-value = 0.024; cluster-averaged descriptive effect size; d_z_ = 0.741, **Figure 4A**).

**Figure 4:**
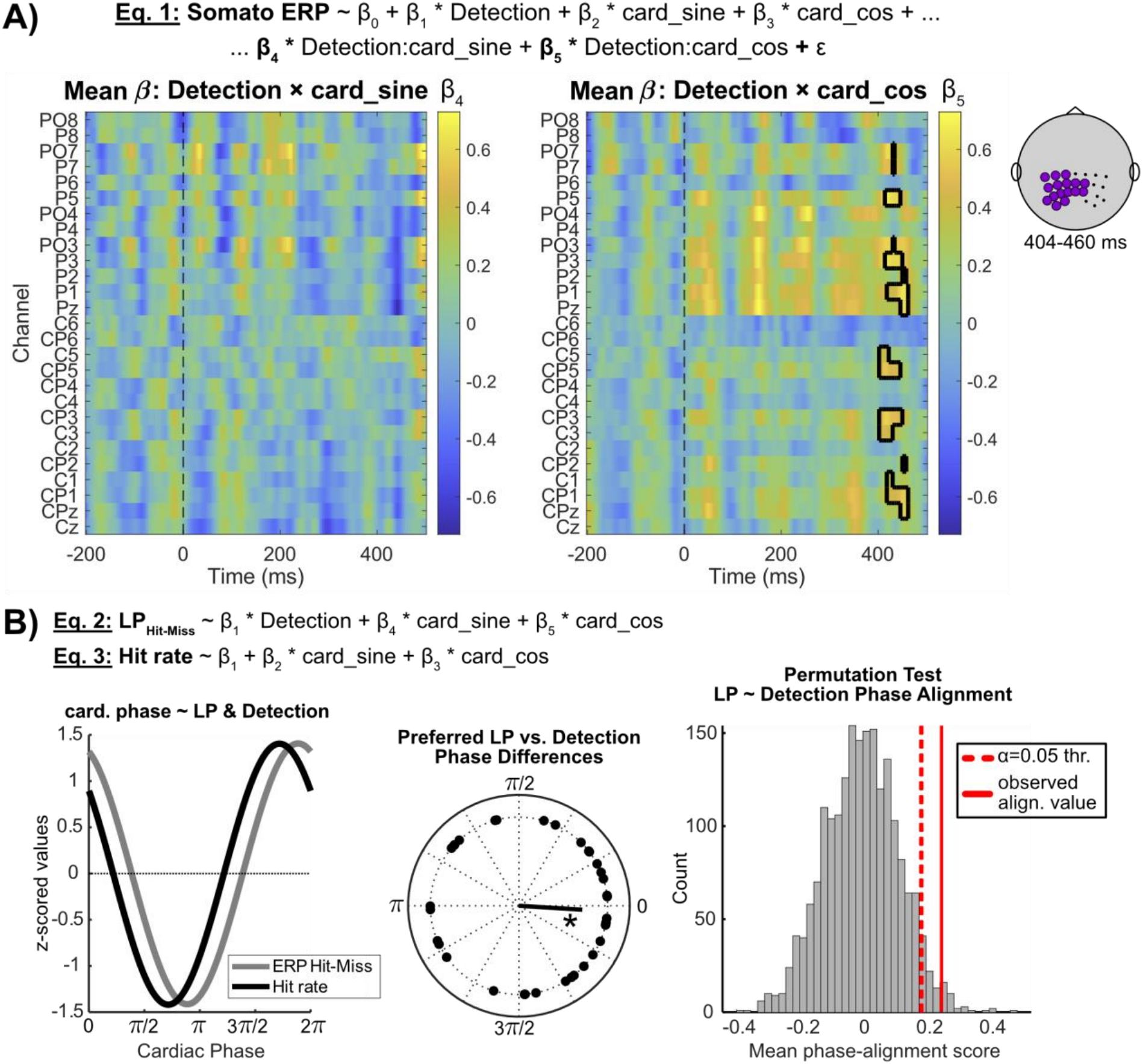
Cardiac phase modulates the somatosensory LP component and stimulus detection behavior similarly. **A)** Regression coefficients for the Detection * Cardiac Phase interaction on somatosensory ERPs, extracted from the model specified in Equation 1. Heatmaps show the interaction coefficients of stimulus detection with the sine and cosine components of cardiac phase (left and right panels, respectively). Black outlines (right panel) denote the cluster of time points and electrodes (also colored in purple on the topoplot inset) showing a significant Detection * Cardiac Cosine interaction on ERP amplitude (cluster-level p < 0.025; 404-460 ms, electrodes: {C1, C3, C5, CPz, CP1, CP2, CP3, CP5, Pz, P1, P2, P3, P5, P7, PO3, PO7}). (ε: error term). Both heatmaps are aligned to stimulus onset (time = 0 ms). **B)** Cardiac phase modulation curves of the detection-related LP amplitude (Hit-Miss difference, obtained from the average of the significant cluster in panel **A**) and somatosensory hit rate, reconstructed from fitted sine and cosine coefficients (Equations 2 and 3 respectively; left). Subject-wise angular differences between the preferred cardiac phases for stimulus detection and the LP component show significant alignment around 0° (middle). Each black dot represents one participant’s angular difference, while the black vector indicates the group mean direction (*: p < 0.05). The permutation null distribution of the group-level phase-alignment statistic is shown on the right (n = 2000), with the observed statistic indicated by the solid red line and the one-sided significance threshold (α = 0.05) by the dashed red line.

To assess whether cardiac phase similarly modulates somatosensory detection and LP, we extracted their cardiac phase modulation curves and participant-specific preferred phases (see **Equations 2 and 3**; **Figure 4B, left**). Angular differences between preferred phases clustered significantly around 0° (circular V-test, mean alignment score: V/N = 0.246, 95% bootstrap CI = [0.004, 0.464], V = 8.84, p = 0.019; **Figure 4B, middle**). A permutation test (n = 2000) comparing the observed mean phase-alignment score (cosine of angular differences) against a circular null distribution generated by independently randomizing each participant’s preferred phase difference confirmed significant positive alignment (p_perm_ = 0.016; **Figure 4B, right**). Together, these findings demonstrate statistically aligned cardiac phase modulation of somatosensory detection and detection-related LP.

Finally, we found no evidence for respiratory phase modulation of early detection-related ERP components in either modality (**Supplementary Figure 6A, B**), whereas an early time window (108-144 ms) over the centroparietal ROI was modulated by the respiratory sine component only in the somatosensory modality (**Supplementary Figure 6C, D**). However, unlike the cardiac phase effects, respiratory phase modulation of this ERP component and somatosensory detection did not show significant alignment (**Supplementary Figure 6E**).

### Heart Rate and ACD Show Modality-Specific Associations with Detection

We next investigated the associations between pre– and post-stimulus cardiac dynamics and perceptual performance by examining trial-by-trial fluctuations in interbeat intervals (IBIs) from pre- to post-stimulus windows. Repeated-measures ANOVAs revealed a significant main effect of Detection on IBI duration (heart period) in the visual modality (F(1, 35) = 11.22, p = 0.002, η_p_² = 0.243), with shorter IBIs (higher heart rate) during Hits than Misses. This difference was significant at all five heartbeat positions including two pre-stimulus (IBI-m2 and IBI-m1), one peri-stimulus (IBI-z), and two post-stimulus (IBI-p1 and IBI-p2) cardiac cycles (all pFDR ≤ 0.011, d_z_ range = [−0.693, −0.448], BF₁₀ range = 3.94-134.23; **Figure 5A, left**). In contrast, no main effect of Detection on IBI duration was observed in the somatosensory modality (F(1, 35) < 0.001, p = 0.997, η_p_² < 0.001; **Figure 5A, right**).

**Figure 5:**
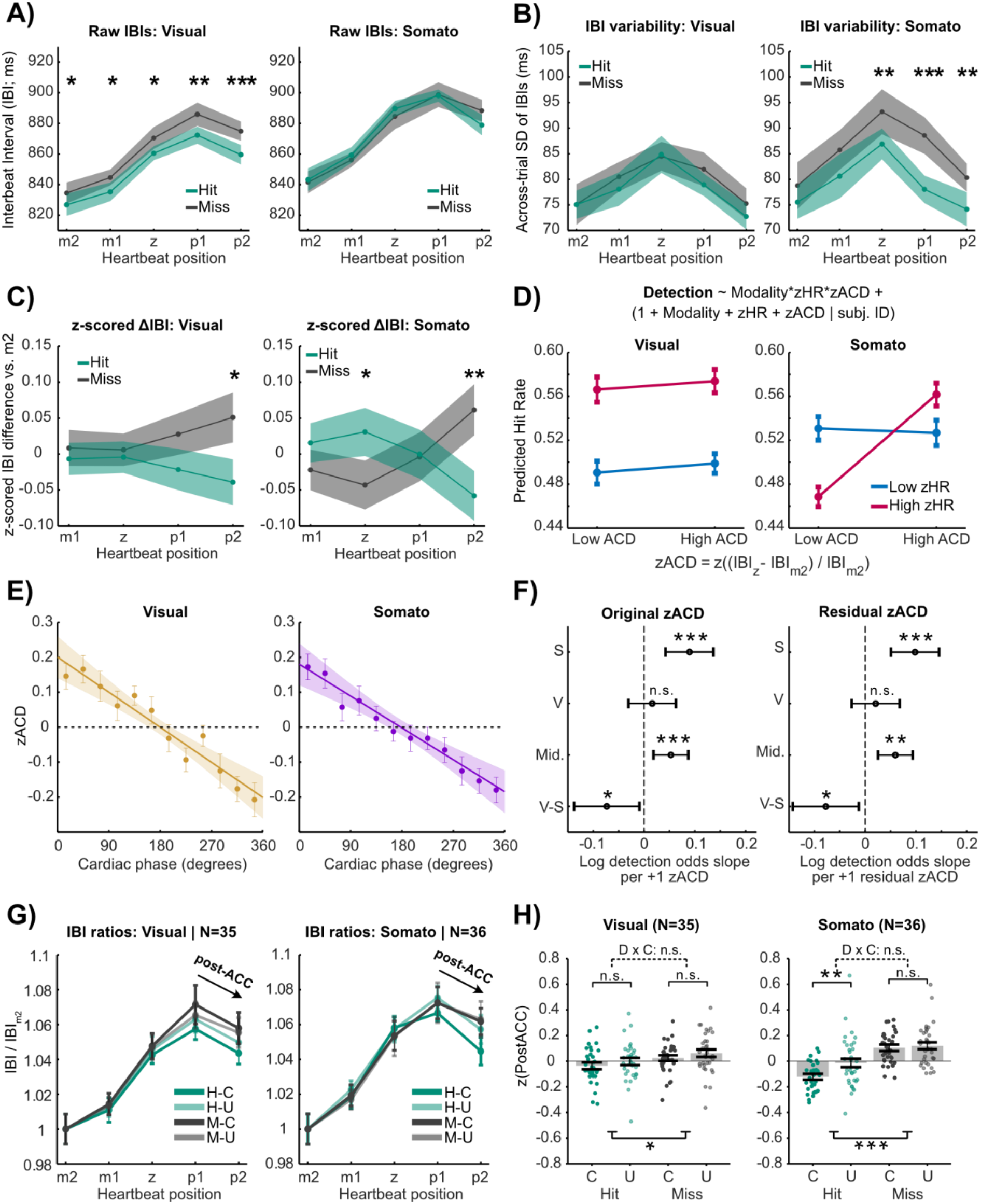
Pre- to post-stimulus heart rate dynamics reveal sensory-specific and sensory-general interactions with stimulus detection. **A)** Raw interbeat interval (IBI) time courses for Hit and Miss trials in visual (left) and somatosensory (right) modalities. **B)** Trial-to-trial IBI variability, quantified as the within-participant standard deviation (SD) across trials at each heartbeat position. **C)** Z-scored cumulative relative IBI changes from the pre-stimulus m2 interval. For **A-C**, asterisks indicate significant Hit-Miss differences corrected for multiple comparisons across heartbeat positions (*p < 0.05; **p < 0.01; ***p < 0.001). **D)** GLMEM predictions of detection probability as a function of z-scored Anticipatory Cardiac Deceleration (zACD), heart rate (zHR), modality, and their interactions (model formula above the panel). Lines represent fixed-effect predictions at low (−1 SD) and high (+1 SD) zACD and zHR. **E)** Linear relationship between cardiac phase and zACD, demonstrating a cardiac phase-dependent and putatively stimulus-locked component of ACD. Shaded areas indicate 95% confidence intervals (CIs) of linear fits; points represent participant-averaged means ± SEMs across 12 cardiac-phase bins. **F)** Modality-specific associations between zACD and detection before (left) and after (right) removing linear cardiac-phase-related variance from zACD, under the model formula in **D** (and **Table 2**). Points and horizontal bars represent log-odds slopes and 95% CIs (S: somatosensory; V: visual; Mid.: modality midpoint; V-S: between-modality slope difference). **G)** IBI time courses normalized to IBI-m2 across detection and confidence categories (H: Hit; M: Miss; C: confident; U: unconfident). **H)** Z-scored post-ACC amplitudes across Detection and Confidence levels. In **G-H**, visual and somatosensory modalities are shown on the left and right, respectively. One participant lacked confident visual Miss trials (N = 35 for this analysis). Dashed and inverted brackets indicate the Detection * Confidence interaction (D x C) and Detection main effect, respectively. Shaded areas in **A-C** and error bars in **D**, **G**, and **H** denote Cousineau-Morey-corrected within-subject 95% CIs.

**Table 2:**
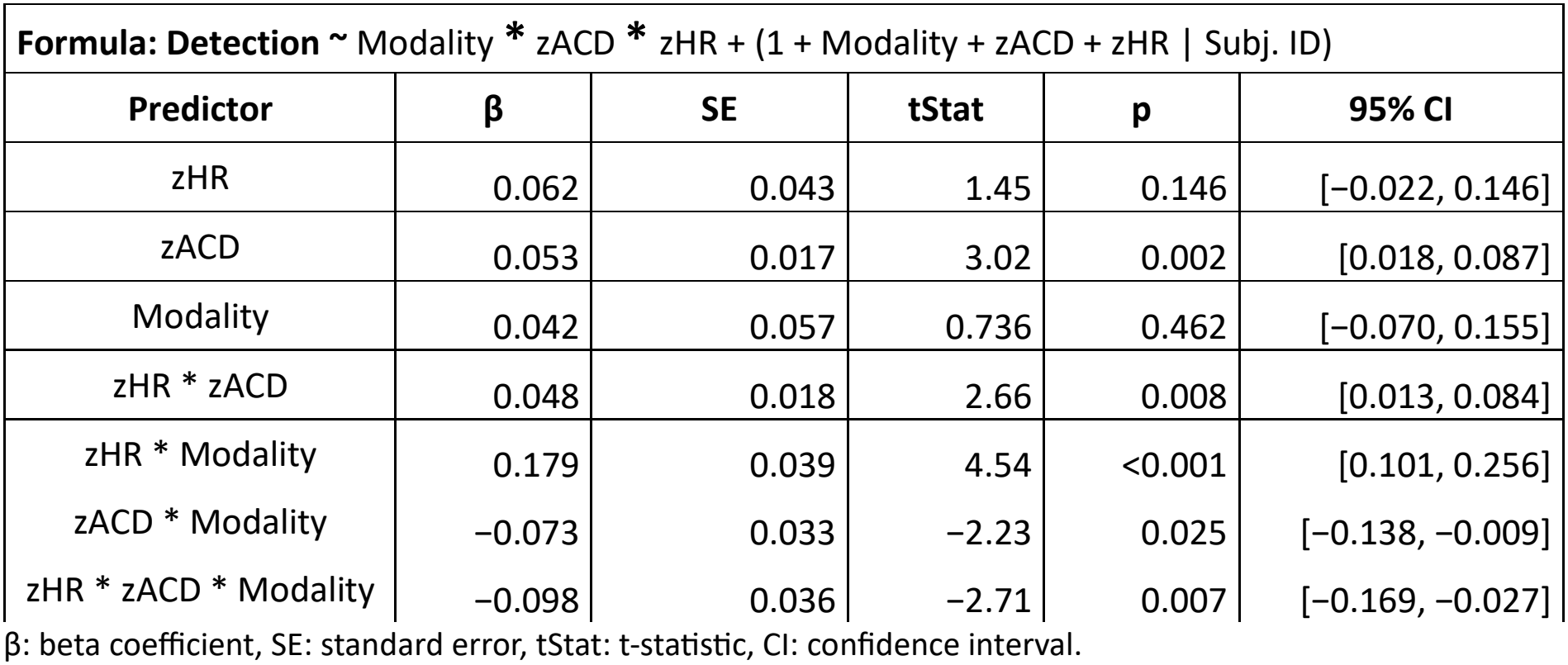
Generalized linear mixed-effects model examining the main and interaction effects of within-subject z-scored ACD, HR, and sensory modality on stimulus detection. The dependent variable was stimulus detection (Hit = 1; Miss = 0). Modality was effect-coded (somatosensory = −0.5; visual = +0.5). Main effects were computed while keeping the effect code for modality at zero. Participant-specific random intercepts and random slopes for all main effects were included.

Variability of IBI durations at each of these five heartbeat positions, on the other hand, was significantly related to Detection in the somatosensory modality (F(1, 35) = 32.27, p < 0.001, η_p_² = 0.480; **Figure 5B, right**), but not visual modality (F(1, 35) = 1.87, p = 0.180, η_p_² = 0.051; **Figure 5B, left**). Post-hoc comparisons revealed significantly smaller variability of the peri-stimulus cardiac cycle (t(35) = −3.30, pFDR = 0.004, d_z_ = −0.550, BF₁₀ = 15.61), and the subsequent p1 (t(35) = −5.25, pFDR < 0.001, d_z_ = −0.875, BF₁₀ = 2674.45) and p2 intervals (t(35) = −3.81, pFDR = 0.001, d_z_ = −0.634, BF₁₀ = 54.18) in the somatosensory Hit vs. Miss trials (**Figure 5B, right**).

Next, we investigated the association between cardiac deceleration and acceleration patterns relative to the m2 interval and stimulus detection. Repeated-measures ANOVAs of standardized cumulative IBI changes (z-scored within-subject at each heartbeat position) revealed significant Detection * Heartbeat interactions in both modalities (Visual: F(3, 105) = 5.61, pGG = 0.009, η_p_² = 0.138; Somatosensory: F(3, 105) = 18.54, pGG < 0.001, η_p_² = 0.346; **Figure 5C**). At the post-stimulus p2 interval, normalized cumulative IBI changes were smaller during Hits than Misses in both modalities (Visual: t(35) = −2.95, pFDR = 0.023, d_z_ = −0.491, BF₁₀ = 6.91; Somatosensory: t(35) = −3.74, pFDR = 0.003, d_z_ = −0.623, BF₁₀ = 45.56; **Figure 5C**). In somatosensory trials, standardized cardiac deceleration from the m2 to z (peri-stimulus interval) was greater during Hits than Misses (t(35) = 2.39, pFDR = 0.045, d_z_ = 0.398, BF₁₀ = 2.14; **Figure 5C, right**), whereas no corresponding difference was observed in visual trials (t(35) = −0.50, pFDR = 0.620, d_z_ = −0.083, BF₁₀ = 0.20).

Given the positive associations of trial-level heart rate with visual detection and standardized pre-to-peri-stimulus cardiac deceleration with somatosensory detection, we next tested the modality-specificity of these relationships in a single GLMEM. The model predicted trial-level detection from within-subject z-scored ACD (IBI change from m2 to z, as represented at the heartbeat position z in **Figure 5C**; zACD), heart rate (mean IBI across m2 to p2, converted to bpm before z-scoring; zHR), modality, and their interactions (**Figure 5D**, **Table 2**). Significant Modality * zACD (p = 0.025) and Modality * zHR (p < 0.001) interactions revealed sensory-specific associations with detection. The significant zACD * zHR * Modality interaction (p = 0.007) further indicated that their combined contributions differed between modalities, with the lowest predicted somatosensory detection rates occurring when reduced cardiac deceleration coincided with higher heart rate, while higher heart rate favored visual detection similarly at low and high ACD. These results indicate the contribution of an earlier (pre- to peri-stimulus) cardiac deceleration component specifically to somatosensory stimulus detection.

The peri-stimulus cardiac cycle might include a component of deceleration in response to the stimulus, in addition to the ‘anticipatory’ deceleration. A prominent characteristic of this rapid, stimulus-locked parasympathetic brake is that its amplitude is influenced by cardiac phase, such that the earlier the stimulus occurs within the cardiac cycle, the more cardiac slowing is observed in the very same interbeat interval ^15,38,39^, which we also observed in our data (**Figure 5E**, **Table 3**). Cardiac phase influenced the zACD amplitudes to similar extents in the two modalities (**Table 3**). Relatedly, using the residualized zACD values after removing the cardiac-phase-related variance did not influence the somatosensory-specific association between zACD and detection (**Figure 5F, Supplementary Table 3**), suggesting that this was likely not due to an additional cardiac deceleration in response to the stimulus in a cardiac phase-dependent manner.

**Table 3:** Linear mixed-effects model examining the main and interaction effects of cardiac phase and sensory modality on the zACD amplitude. Cardiac phase at each trial was operationalized as [(cardiac phase (deg) − 180)/180] to reveal linear interactions between cardiac phase and zACD amplitude. Modality was effect-coded (somatosensory = −0.5; visual = +0.5). Main effects were computed while keeping the effect code for modality at zero. Participant-specific random intercepts and random slopes for fixed effects were included.

| **Formula: zACD ~** cardiac phase **\*** Modality + (1 + cardiac phase + Modality \| Subj. ID) |  |  |  |  |  |
| **Predictor** | **β** | **SE** | **tStat** | **p** | **95% CI** |
|---|---|---|---|---|---|
| cardiac phase | −0.192 | 0.026 | −7.48 | <0.001 | [−0.242, −0.141] |
| Modality | 0.002 | 0.015 | 0.119 | 0.905 | [−0.028, 0.031] |
| cardiac phase * Modality | −0.018 | 0.026 | −0.704 | 0.482 | [−0.070, 0.033] |

β: beta coefficient, SE: standard error, tStat: t-statistic, CI: confidence interval

Repeating the GLMEM presented in **Table 2** using exclusively pre-stimulus IBIs (only IBI-m2 and IBI-m1) confirmed the visual-specific association between zHR and detection, alongside a non-significant trend towards an association between zACD and detection in the somatosensory modality (**Supplementary Figure 7A, Supplementary Table 4**). However, excluding the peri-stimulus cycle omits, on average, the final 434.4 ms of the anticipation window, while the last included IBI starts 1283.2 ms before stimulus onset (**Supplementary Figure 7B**). Including the peri-stimulus cycle therefore better captures the full extent of ACD, while its putatively stimulus-locked component can be controlled for through its dependence on cardiac phase.

To explore whether the association between heart rate and visual detection is related to pupil-linked arousal, we analyzed a second dataset from our recent study using an almost identical visual stimulus detection task (N = 28, see **Supplementary Methods – Pupil Control Dataset**) ^40^. We found trial-by-trial positive co-fluctuations between heart rate (HR) and pupil size (p < 0.001; **Supplementary Table 5**). Pupil size was larger during high- than low-HR trials (p = 0.001; **Supplementary Figure 8A**), and participant-wise HR ∼ pupil size correlations were significantly positive (p < 0.001; **Supplementary Figure 8B**). A multi-level mediation analysis revealed that the effect of HR on visual detection was partially mediated by pupil size (cluster-based bootstrap test (**Supplementary Methods**); β_a*b_ = 0.016, 95% CI [0.006, 0.031], p_bootstrap_ = 0.004; **Supplementary Table 5**). These results support an arousal-based mechanism by which momentary (at the single-trial level) increases in heart rate are associated with better visual stimulus detection (likely through co-fluctuations with pupil size).

### Post-Stimulus Cardiac Acceleration Tracks Both Detection and Confidence

Given previous findings linking post-stimulus cardiac acceleration to both stimulus detection and confidence in visual and somatosensory modalities ^18,19,24^, we further investigated how post-stimulus cardiac acceleration varied as a function of these variables. Since cardiac acceleration started with the IBI after stimulus onset (IBI-p1; **Figure 5G**), we operationalized post-stimulus cardiac acceleration (post-ACC) as the [IBI-p2 − IBI-p1] difference, divided by IBI-p1 and z-scored within-subject. Therefore, more negative values indicated more cardiac acceleration. Modality-specific two-way repeated-measures ANOVAs showed that only detection had a significant effect on post-ACC amplitude in the visual modality (F(1, 34) = 4.98, p = 0.032, η_p_² = 0.128), whereas both detection (F(1, 35) = 28.83, p < 0.001, η_p_² = 0.452) and confidence (F(1, 35) = 6.51, p = 0.015, η_p_² = 0.157) were positively associated with stronger post-ACC in the somatosensory modality (**Figure 5H**). A three-way repeated-measures ANOVA further revealed that the Hit vs. Miss difference in post-ACC amplitudes was significantly larger in the somatosensory than in the visual modality (Detection * Modality interaction effect; F(1, 34) = 9.12, p = 0.005, η_p_² = 0.212) whereas the difference between post-ACC amplitudes in Confident vs. Unconfident trials did not differ significantly between modalities (Confidence * Modality interaction effect; F(1, 34) = 0.860, p = 0.360, η_p_² = 0.025). In addition to the standardized differences between IBI-p1 and IBI-p2, raw values and values relative to IBI-m2 of these post-stimulus IBIs in each stimulus detection and confidence condition are shown in **Supplementary Figure 9** and **Supplementary Table 6**.

### No Evidence That Pre-Stimulus HEPs Predict Stimulus Detection

Finally, we assessed whether pre-stimulus Heartbeat Evoked Potential (HEP) amplitudes were associated with stimulus detection. Prior to controlling for non-heartbeat-locked drifts in the anticipatory window, late HEP components after the R-peak (> 400 ms) were negatively associated with stimulus detection in similar centroparietal regions in both visual and somatosensory modalities (**Figure 6, left column**). However, upon correction by subtracting surrogate HEPs from real HEPs (see **Methods – HEP Analysis**), it was revealed that the aforementioned differences were mainly due to non-heartbeat-locked negative drifts in the same window (i.e., Contingent Negative Variation (CNV), associated with anticipatory attention ^41,42^), which were larger in Hit trials (**Figure 6; middle and right columns**).

**Figure 6:**
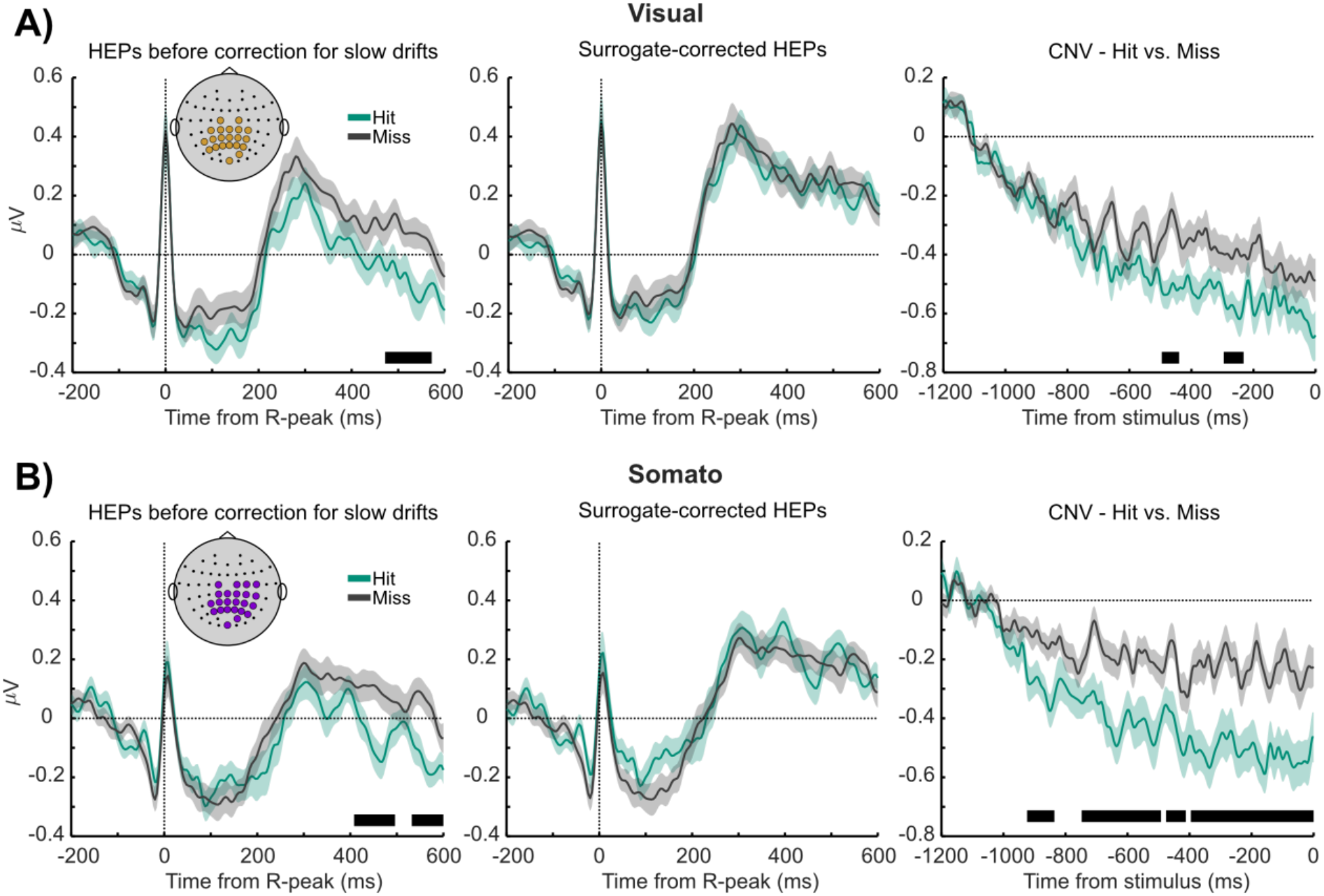
Pre-stimulus Heartbeat Evoked Potentials (HEPs) do not predict stimulus detection after controlling for non-heartbeat-locked slow drifts. **A)** The R-peak-locked cortical activity (HEPs) averaged across the electrodes part of the significant spatial cluster for Hit vs. Miss HEP difference before correction for slow drifts (left; yellow on the topoplot). After correction of the non-heartbeat-locked activity in the same pre-stimulus window, there were no significant differences between Hit vs. Miss trials (middle; the time course is derived from the same set of electrodes in the left panel, p > 0.05 for all candidate clusters). The Contingent Negative Variation (CNV), an anticipatory slow drift in cortical activity, suggests that the Hit-Miss differences in HEPs observed before surrogate correction may primarily reflect differences in CNV amplitude (right). CNVs were also extracted from the spatial cluster on the left panel, and were computed as the ERP time courses between −1000 and 0 ms relative to the stimulus onset, while taking the [−1200, −1000] ms window as the baseline. **B)** Same results in the somatosensory modality. Thick, black horizontal bars at the bottom of the left and right panels indicate the time windows showing significant Hit vs. Miss differences (temporal cluster-based permutation tests, p < 0.05). Shaded areas represent the between-subject SEM.

## Discussion

Here, we found that cardiac signals influenced the detection of near-threshold stimuli in two ways that differed between the sensory modalities. Somatosensory detection decreased in late systole, and a late cortical response followed the same cardiac phase preference for detection at the group level, whereas visual detection showed no significant cardiac phase modulation but rose with momentary increases in heart rate. Below, we discuss our findings in the context of previous literature and their implications for understanding how visceral, particularly cardiac, signals shape sensory perception across modalities and two different timescales.

Cardiac phase at stimulus onset modulated somatosensory detection robustly, with detection being least likely when the stimulus was presented during late systole, consistent with previous findings ^16–19^. Cardiac phase modulation was larger in amplitude and more robustly observed in the somatosensory vs. visual modality, evidenced by significant interaction effects between cardiac phase and sensory modality in multiple analytical approaches based on binned and continuous cardiac phase values. In the visual modality, some studies suggest a significant influence of cardiac cycle on visual perceptual processes such as reduced interference of distractor stimuli in systole ^20,21^, or impaired visual discrimination when the target is presented synchronously to R-peaks ^43^. However, several previous studies found no significant difference in visual detection and/or discrimination in systole and diastole ^22–25^. Here, using both binned and continuous cardiac phase analyses, we consistently found a significant decrease in somatosensory detection, while a corresponding phase effect was not revealed in the visual modality (even though complete absence of such an effect cannot be concluded). Therefore, our within-subject comparison suggests that the aforementioned discrepancies reflect a dissociation in how cardiac-cycle-locked afferent signals interfere with visual and somatosensory processing, rather than between-study methodological differences in the previous literature.

Somatosensory detection rates were the lowest after a certain delay following the previous heartbeat in the current study, with a predicted minimum at ∼128.5° in the circular cardiac cycle. Similarly, Grund et al. ^18^ reported minimum detection at 250-300 ms after the R-peak (corresponding to ∼111-133° in the cardiac cycle). They also measured the pulse wave arrival time at the finger, and found that it coincided with the timing for lowest somatosensory detection rate. Together, these findings support the idea that weak external stimuli are harder to detect when they may be confused with pulse-related signals at the finger ^16,18^. Although the pulse wave arrival time was not measured in the current study, further support for this account comes from our finding that cardiac phase modulation was significantly stronger for somatosensory than visual detection, with no significant modulation observed in the latter. Relatedly, the brain may predict the timing of heartbeats and subsequent pulse wave arrival at peripheral sites. Given that arterial pulsations and external somatosensory stimulation are processed through overlapping afferent somatosensory pathways ^26^, top-down attenuation of their afferent signals during this period may reduce the likelihood of mistaking interoceptive signals for external stimuli ^16,18^. Such attenuation may be less relevant for vision, where interoceptive and exteroceptive signals do not compete in the same manner at the sensory receptor and afferent pathway levels ^44^. In addition, cortical registration of baroreceptor activity could interfere with somatosensory more than visual processing, since the somatosensory but not visual cortex has been associated with autonomic processing ^3^. In sum, the stronger cardiac phase modulation in the somatosensory modality may be due to several central and peripheral processes being at play.

Cardiac phase specifically modulated the somatosensory Late Positivity (LP), at ∼400-460 ms after stimulus onset over a broad parietal region, with reduced amplitude during systole according to the Estimated-Latency-based binning and the corresponding analyses with continuous cardiac phase values. LP has been associated with post-perceptual processes related to decision-making and decision criteria ^45^. The selective modulation of this later neural correlate of somatosensory detection may reflect the aforementioned top-down attenuation of somatosensory processing around the anticipated arrival of the peripheral pulse wave. Such attenuation may preferentially affect later processing stages, reducing the likelihood that stimulus-evoked activity in the primary somatosensory cortex propagates to wider cortical networks involved in perceptual decision-making and conscious access, as argued for a similar systolic decrease in P300 amplitude before ^16^. The modality-specificity of systolic interference at the neural level also emerged when the systolic window was shifted by 200 ms relative to the R-peak, encompassing the period of peripheral pulse wave arrival and subsequent pulse wave activity up to even more than 500 ms post R-peak, recorded with finger photoplethysmography (PPG) previously ^18^. Continuous phase analyses also revealed a similar spatiotemporal ERP cluster with reduced amplitudes during late systole, pointing towards a greater involvement of delayed rather than fast-acting heartbeat-locked afferent signals ^34^. By directly comparing subject-level cardiac phase modulation curves of somatosensory detection and LP, we also demonstrated that the preferred cardiac phases aligned for the two measures, providing evidence for a neural correlate of the cardiac phase effect on somatosensory detection.

Anticipatory Cardiac Deceleration (ACD) is proposed as an adaptive mechanism to enhance attentional allocation to external signals by decreasing the frequency of heartbeats and reducing the precision assigned by the brain to cardiac interoceptive processing ^7,46^. Based on our findings that the interference by heartbeat-locked interoceptive events is stronger in somatosensation, ACD might be functionally more relevant to somatosensory detection ^7^. In somatosensory Hit trials (vs. Misses), lower trial-to-trial IBI variability from the peri-stimulus cycle onward accompanied stronger pre- to peri-stimulus cardiac slowing, although raw IBIs did not differ. A mixed-effects modeling approach further revealed that trial-to-trial fluctuations in ACD and heart rate were associated with somatosensory and visual detection, respectively. Importantly, the peri-stimulus cardiac cycle starts towards the end of the fixed 2-second Warning interval (thus when the anticipation is expected to peak), and ends at the early post-stimulus period. Although a stimulus-evoked component might have theoretically contributed to the peri-stimulus IBI variability and ACD, such a stimulus-locked response is typically associated with a general orienting response to novel stimuli, also in the visual modality as observed in our dataset ^38,39^. Instead, the pre- to peri-stimulus deceleration and the decrease in the peri-stimulus IBI variability in this study were associated with specifically somatosensory detection. This is in support of a functionally relevant role of ACD specific to the somatosensory modality, consistently reducing the frequency of the interfering heartbeat-locked afferents in this modality to facilitate somatosensory perceptual processes.

Conversely, higher heart rate was associated with visual detection on a trial-to-trial basis. Our analysis of a second dataset from a visual near-threshold stimulus detection task with synchronous pupillometry and ECG revealed that pre-stimulus pupil size partially mediated the association between heart rate and visual detection. The co-fluctuation of heart rate and pupil size may reflect shared fluctuations in autonomic arousal, potentially involving the locus coeruleus-noradrenergic system associated with pupil-linked arousal ^47,48^, in turn favoring visual detection.

Post-stimulus cardiac acceleration, on the other hand, was reduced in Miss (vs. Hit) trials in both modalities, supporting the association between a cardiac slowing component and perceptual uncertainty ^18,49^. Confidence had a main effect on acceleration amplitude in the somatosensory modality with confident detection being associated with a stronger cardiac acceleration compared to unconfidently detected trials. This could be interpreted as a cardiac slowing component due to uncertainty ^18^. High confidence, combined with successful detection, might also reliably signal the end of the anticipatory window. So, the post-stimulus cardiac acceleration can directly start with the first R-peak after stimulus onset. The absence of confident detection, on the other hand, might render the arrival of the second delay window (see **Figure 1**) necessary, as the participants can only then be sure that the anticipation period has ended. As a result, the start of post-stimulus acceleration might have been delayed, decreasing the observed cardiac acceleration response. Our null finding regarding the corresponding confidence-specific effect in the visual modality is difficult to interpret, partially due to overall somatosensory confidence levels being significantly higher than visual confidence in this study. Importantly, the trials with successful detection were already accompanied by higher heart rate in the visual modality, as discussed above, which might have obscured an additional confidence-related acceleration in this modality. Finally, given the potential overlap of the behavioral and neural correlates of perceptual awareness and confidence ^50^, future studies employing more fine-grained confidence ratings and analysis approaches that dissociate stimulus detection from confidence (e.g., decoding with confidence-matched trials) could help clarify the distinct contributions of confidence to the cardiac dynamics reported here.

Contrary to previous reports ^16,24^, we could not find evidence for a predictive power of pre-stimulus HEP amplitudes on subsequent stimulus detection in either modality. The apparent Hit vs. Miss differences in HEP amplitudes before correction by surrogate procedures ^51^ were largely attributable to anticipatory slow cortical activity, consistent with the Contingent Negative Variation (CNV), which is also larger before trials with better performance or faster responses in tasks such as visual random-dot motion discrimination, go/no-go task, and auditory reaction-time task ^42,52,53^. Our finding highlights the importance of accounting for heartbeat-unrelated EEG activity when relating pre-stimulus HEPs to perceptual performance ^51^, while also retaining the possibility that methodological differences, including EEG vs. magnetoencephalography (MEG) recordings ^24^, the exact perceptual/cognitive function measured (e.g., self-relatedness ^54^), or differences in experimental design and participant samples ^16^, may have contributed to the inconsistent findings.

We acknowledge that the scarcity of false alarm reports in this study prevented reliable estimation of perceptual sensitivity and decision criterion in the framework of Signal Detection Theory ^55^. This limitation primarily reflects a trade-off in our study design: we used long pre– and post-stimulus windows to characterize cardiac dynamics while avoiding interference from motor responses. This constrained both the total number of trials and therefore the number of stimulus-absent trials, while enabling us to reliably eliminate the motor actions corresponding to button presses as a potential explanation for the between-condition differences in cardiac dynamics reported above. Future studies using a larger number of shorter trials could reveal separate associations with perceptual sensitivity and decision criterion.

Finally, we compared vision and somatosensation in the current study because previous findings in these two senses appeared to conflict. Extending this approach to other sensory modalities, such as audition, would help establish the extent to which cardiorespiratory influences on perception are modality-specific or shared across sensory systems.

In conclusion, our findings reveal modality-specific pathways through which cardiac physiology shapes perceptual processing. We demonstrate that cardiac phase interacts with somatosensory perception and identify the Late Positivity component as a neural correlate of this effect through the alignment of behavioral and neural cardiac phase preferences. Meanwhile, in the visual modality we find no evidence for a significant cardiac phase effect at either the behavioral or the neural level. We further provide evidence for a functional role of anticipatory (pre- to peri-stimulus) cardiac deceleration in optimizing perception in a sensory system that is more susceptible to interference from cardiac signals. Conversely, the positive association between trial-to-trial heart rate and visual detection points towards a role of pupil-linked autonomic arousal in visual perception. Together, these findings highlight distinct physiological mechanisms through which cardiac dynamics may influence perception across sensory modalities and complementary timescales.

## Methods

### Participants

Participants were recruited from the internal database of the Max Planck Institute for Human Cognitive and Brain Sciences in Leipzig, Germany. Exclusion criteria included neurological, psychiatric or cardiovascular conditions, chronic illnesses, or self-reported symptoms of a cold at the time of planned study participation. A total of 37 participants attended the experiment; one participant could not complete the first session due to feeling unwell and was excluded from data analysis. Only right-handed participants, as self-described, were included to standardize the somatosensory stimulation on the non-dominant left hand. All participants provided informed written consent before their first experimental session and completed two experiment sessions separated by 9.25 ± 8.29 days (mean ± SD; range: 1-30 days). Results were pooled across participants’ self-reported sex. Gender– or sex-specific analyses were not performed, as the study was not designed or powered to investigate potential differences across these groups.

### Experimental Setup and Data Acquisition

Participants were seated in a sound-proof experiment cabin, in front of a display monitor with a 60 Hz refresh rate and 1600*1200 pixel resolution (FlexScan 2133, EIZO Corporation, Hakusan, Ishikawa, Japan), with an eye-to-screen distance of 80 cm.

Electrocardiography (ECG), respiration, and scalp electroencephalography (EEG) data were acquired simultaneously during a 5-minute resting state measurement (eyes open) and the entire experiment session. A 64-channel EEG system (NeurOne, Bittium, Oulu, Finland) was used for the EEG data acquisition, with passive sintered Ag/AgCl ring electrodes (EasyCap GmbH, Herrsching, Germany). Electrodes were positioned according to the extended international 10-20 (10-10) system, with the ground electrode at FPz and the online reference electrode at FCz. A single electrode for ECG (over the left iliac region) and one for vertical electrooculography (below the right eye) were used. The impedance of all electrodes was decreased below 5 kΩ prior to experimental conduct. For respiratory data acquisition, a reusable three-way nasal/oral thermocouple airflow sensor (SleepSense, R74-1401; GVB-geliMED GmbH, Bad Segeberg, Germany) was used. All physiological data were recorded at 1000 Hz.

### Behavioral Paradigm

Participants performed a near-threshold stimulus detection task in visual and somatosensory modalities. The trial sequence (see **Figure 1A**) was identical between modalities except for the stimulus identity and presentation duration. Each trial started with Fixation (1-2 s) and Warning (2 s) phases preceding the target stimulus onset. The target stimulus was a black-and-white annular grating flashed briefly on the screen in the visual task, and an electrical pulse to the left index finger in the somatosensory task. After stimulus offset, the warning sign remained for another 0.5 seconds (Delay #1), followed by a longer 2.5-s delay period (Delay #2). Participants then reported whether they had seen/felt the target (‘Yes’/’No’) and whether they were confident in this decision (‘Confident’/’Unconfident’; left/right response-option positions randomized and counterbalanced within blocks). Participants were instructed to respond with their right index finger. Both response windows closed upon response or after 3 s.

Each experimental session consisted of three visual and three somatosensory task blocks of 50 trials each: 40 stimulus-present and 10 stimulus-absent (catch) trials. The visual (V) and somatosensory (S) blocks were interleaved, such that the order of blocks in a session was either V-S-V-S-V-S or S-V-S-V-S-V. Block order was counterbalanced across participants and was reversed between their two sessions. Participants completed 300 visual and 300 somatosensory trials in total.

Each task’s first block started with a 10-trial demo in order to familiarize participants with the trial sequence and the electrical finger stimulation in the somatosensory task. Before each block, the stimulus intensity corresponding to 60% detection was estimated in three steps using the Palamedes Toolbox v1.9.0 ^56^. These steps consisted of 25 adaptive staircase trials, 25 trials using a Bayesian procedure to refine the psychometric function, and 10 validation trials (seven stimulus-present, three stimulus-absent). Before the second and third blocks of each modality, the first two steps were shortened to 15 trials. The experimenter inspected the estimated psychometric curve and adjusted the intensity for the next block if necessary. Threshold trials followed the main trial sequence (see **Figure 1A**), except for a shorter Fixation period (0.5-1 s) and no Delay #2.

### Stimulus Properties

All visual display stimuli were presented using the Psychtoolbox v3.0.19 ^57^ in MATLAB (R2020a, MathWorks, Natick, MA, USA). The visual target stimulus was an annular grating with a spatial frequency of five cycles per degree of visual angle. The inner and outer rings of the annulus were 1.5° and 2° of visual angle from the center of the screen, respectively. The grating orientation was randomly selected from a set of 20 possible orientations evenly distributed between 0° and 180° in each trial. It was displayed for ∼16.67 ms on each stimulus-present trial. Visual stimulus intensity was controlled by adjusting the nominal Michelson contrast of the grating. Contrast was set to zero in stimulus-absent trials. Near-threshold contrast estimations were different for each participant, but ranged from 1.54% to 7.68% (mean ± SD: 2.54 ± 1.06%). The somatosensory stimulus was applied with a constant current stimulator (DS5, Digitimer), as a single square-wave pulse of 0.2 ms. Estimated near-threshold intensities ranged from 1.34 to 4.44 mA (mean ± SD: 2.34 ± 0.71 mA).

## Data Pre-Processing

All data pre-processing and analysis steps were performed in MATLAB (R2022b).

### EEG Pre-Processing

EEG pre-processing was performed by using FieldTrip software ^58^, EEGLAB toolbox ^59^, and custom MATLAB scripts. Data from each experiment session were band-pass filtered (0.5-40 Hz) using linear zero-phase non-causal FIR filters and downsampled to 250 Hz. All blocks of each session were then concatenated. A copy of the concatenated set was obtained with heavier filtering at 1-30 Hz, and the subsequent Independent Component Analysis (ICA) was performed on this copy with EEGLAB’s pop_runica() function, and component weights were transferred to the original copy afterwards. Channels with excessive noise were determined based on manual investigation of power spectra of all channels, and excluded from the ICA step. On average, 0.44 ± 1.05 (mean ± SD) channels had to be excluded. EEG segments with amplitudes exceeding ±1000 µV in any channel were also excluded from the ICA. The 35 independent components (ICs) that explain the greatest proportion of variance in the data were visually inspected, and the ICLabel component classifier ^60^ was used to estimate their source. Components classified as blinks or muscle artifacts with ≥ 90% probability were removed, verified and edited after visual inspection of IC topographies and time courses if necessary. On average, 11.49 ± 4.73 (mean ± SD) ICs were removed. Channels excluded from the ICA step were interpolated, and data were re-referenced to the common average.

Pre-processed continuous data were epoched between −2.5 and +3 seconds around the stimulus onset. Noisy epochs were marked first automatically, as epochs that contain amplitudes exceeding ±1000 µV in any channel, and then by manual investigation. A mean (SD) of 2.67 ± 2.99 epochs were excluded from further analysis. Baseline subtraction was applied to the window of −200 to 0 ms relative to stimulus onset.

### ECG Pre-Processing

Raw data were band-pass filtered at 0.5-45 Hz, and R-peaks were determined with the CARE-rCortex toolbox ^61^ and verified manually. T-wave peaks were detected using the Modified Teager Energy Operator (MTEO) algorithm implemented in BioSigKit ^62^. The point of maximum slope after the detected T-wave peak was identified and the intersection of its tangent with the local ECG baseline was taken as the T-wave offset. For each trial, the cardiac phase at stimulus onset was calculated as the time elapsed between the preceding R-peak and stimulus onset, divided by the R-R interval encompassing the stimulus, and multiplied by 2π or 360 for radian or degree units, respectively.

### Respiratory Data Pre-Processing

Raw data were band-pass filtered at 0.1-0.8 Hz with the same FIR filter function as used for the pre-processing of the EEG data. Maxima (exhalation onsets) and minima (inhalation onsets) of the filtered respiratory signal were determined by the CARE-rCortex toolbox ^61^ and then manually corrected if necessary. Respiratory phase at stimulus onset was calculated in the same way as cardiac phase, using consecutive inhalation onsets instead of R-peaks.

## Statistical Methods and Data Analysis

### Cardiac Phase Binning Approaches

Trials were categorized into cardiac phase bins of ‘systole’ and ‘diastole’ at stimulus onset according to two different approaches, reviewed in Caparco et al. ^34^. The so-called Physiological approach categorizes trials with stimulus onset falling between the R-peak and the following T-offset as systolic, and a window of the same duration immediately preceding the next R-peak as diastolic ^16,34^. The ‘Estimated-Latency’ approach, on the other hand, accounts for the time required for baroreceptor afferent signals to reach the brain, estimated at 180-320 ms ^34^. We chose to shift the systolic window by 200 ms (relative to the Physiological systolic window) for the Estimated-Latency approach. This choice was informed by the group-level R-peak to T-offset interval (mean ± SD = 353.11 ± 52.00 ms) and the R-R interval (mean ± SD = 903.72 ± 135.48 ms) values, yielding approximate systolic and diastolic windows of 200-553 and 551-904 ms after the preceding R-peak, respectively. Larger shifts would have led to substantial overlaps between the systolic and diastolic analysis windows. We still discarded the trials that were classified as both systole and diastole from the related analyses (visual mean ± SD = 19.28 ± 25.21, somatosensory mean ± SD = 16.39 ± 23.41; **Supplementary Table 7**). We complemented the phase-binning analyses by treating cardiac phase as a continuous circular variable (thereby not depending on systole and diastole window choices), which also served to address potential differences between the two binning approaches arising from unequal numbers of excluded trials.

### Behavioral Parameters

Stimulus detection (‘Yes’/’No’) and confidence (‘Confident’/’Unconfident’) constituted the primary behavioral measures. We also aimed to analyze the criterion and sensitivity parameters in the Signal Detection Theory (SDT) framework, but the parameter estimations were unstable due to low false alarm rates. Given the low number of false alarms (on average only 1.37 per participant per modality and cardiac phase condition), approximately 40% of participant-level condition-specific false alarm rates were zero across both phase-binning approaches. Consequently, cardiac phase-specific estimates of perceptual sensitivity (d′) and response criterion (c) would frequently require corrections for extreme proportions and potentially be disproportionately influenced by individual false alarm trials (see **Supplementary Table 1**). We therefore refrained from drawing conclusions regarding cardiac phase-dependent changes in perceptual sensitivity and response criterion within the SDT framework.

### Statistical Analyses

In general, paired t-tests for a single predictor; two– and three-way repeated-measures ANOVAs for multiple predictors were used to test effects on continuous dependent variables. All tests were two-tailed unless stated otherwise. Post-hoc t-tests were conducted with Benjamini-Hochberg correction, also supported with JZS Bayesian paired t-tests for Bayesian Factor analysis. Cohen’s d_z_ and partial η^2^ (η_p_^2^) were used for reporting the effect sizes corresponding to paired t-tests and ANOVAs, respectively. If sphericity was violated in repeated-measures ANOVA tests (GG_epsilon_<1), Greenhouse-Geisser correction was applied. Uniformity of cardiac and respiratory phase distributions was assessed using circular Rayleigh tests. Group-level phase-locking vectors were compared using parametric paired-sample Hotelling’s tests for equal angular means, implemented in the Circular Statistics Toolbox ^63^. For group-level circular analyses, individual participants’ mean phase directions were weighted by their corresponding resultant vector lengths. Same correction for multiple tests (Benjamini-Hochberg) was used in circular analyses.

Generalized Linear Mixed-Effects Models (GLMEMs; MATLAB’s fitglme() function) were used to assess the contributions of categorical and continuous trial-level predictors to a binary parameter. If applicable, continuous predictors were z-transformed within participants. Participant-specific intercepts and slopes for continuous variables (where applicable) were included as random effects. In the models comparing two sensory modalities, the somatosensory and visual trials were effect coded as −0.5 and +0.5, respectively. Comparisons between the full and reduced versions of models (e.g., with vs. without an interaction term) were performed by log-likelihood ratio tests using the compare() function in MATLAB. Linear Mixed-Effects Models (LMEMs; MATLAB’s fitlme() function) were used when the dependent variable was continuous instead of binary.

Below, we list case-specific statistical analysis approaches:

### Detection-Related ERP Analysis

ERP analyses focused on a priori regions of interest (ROIs) based on the previous literature on the neurophysiological correlates of stimulus detection ^16,32,64,65^. We examined early detection-related components, and a Late Positivity (LP) component in each sensory modality. Somatosensory N140 activity was assessed over contralateral central electrodes C4 and C6, where the preceding P50 response was prominent and where comparable somatosensory detection paradigms have identified the N140 ^16^. P1 and Visual Awareness Negativity (VAN) were assessed over the occipital O1, Oz, and O2 electrodes ^40,65^. Since the LP has been reported across relatively broad and variable centroparietal regions, we determined its ROI as all central to parieto-occipital electrodes posterior to FCz (reference). Given the relatively long time windows in which particularly the VAN and the LP components are observed ^16,40,66^, we only limited the upper end of our analysis window to the end of Delay #1 period at 500 ms after stimulus onset (therefore investigated the full ERP time courses in the pre-determined electrodes from −200 to 500 ms relative to the stimulus onset, see **Supplementary Figure 3**). Since there were no Hit vs. Miss differences in the visual ERP responses around the +100 ms window corresponding to the P1 component (**Supplementary Figure 3A**), this component was not further investigated in our analyses.

Within these ROIs, we assessed the influence of cardiac and respiratory phase categories (systole vs. diastole, and inhalation vs. exhalation) and continuous phase values on the amplitude of each detection-related ERP component. 2*2 within-subject cluster-based permutation tests (n = 5000) were used to assess the interaction effect of phase bin and stimulus detection on ERP amplitude. Specifically, the average Miss-trial ERPs were subtracted from Hit-trial ERPs, and the difference waveforms in the two cardiac or respiratory phase categories (e.g., Hit-Miss difference in systole vs. Hit-Miss difference in diastole) were compared to each other. The threshold for sample-level cluster forming and cluster-level significance were p = 0.05 and p = 0.05/2, respectively. To estimate effect sizes corresponding to cluster-based permutation test results, ERP amplitudes were averaged across the electrode-time samples comprising each significant spatiotemporal cluster or, in the absence of significant clusters, across all electrode-time samples within the predefined analysis window ^67^. These effect sizes are reported only as post-hoc, descriptive values.

For the ERP analyses with continuous phase values, we utilized trial-level mass-univariate linear modeling. Cardiac or respiratory phase values were represented with their sine and cosine components. For each participant, a model of the following formula was fitted to single-trial ERP amplitudes at each electrode and time point between −200 to 500 ms with respect to the stimulus onset:

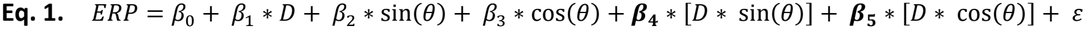

wherein D is the binary parameter for stimulus detection. The differences between the phase-dependent modulation of ERP amplitudes in Hit (D = 1) vs. Miss (D = 0) trials were quantified by the β_4_ and β_5_ coefficients. At the group-level, these interaction coefficients were tested in cluster-based permutation tests across each electrode and time sample.

Phase modulations of ERP differences between two conditions (e.g., Hit (D = 1) vs. Miss (D = 0) trials) were derived from the previous equation as:

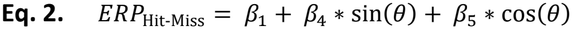

To extract comparable participant-level behavioral modulation curves by cardiac phase, the following harmonic regression model was used:

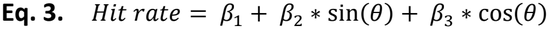

Phase values that yield the maximum ERP and hit rate values for each participant were obtained by θ = atan2(β_4_, β_5_) and θ = atan2(β_2_, β_3_), respectively.

### HEP Analysis

HEPs were extracted from the pre-stimulus ‘Warning’ window of −2000 to −600 ms relative to stimulus onset, and data were epoched between the −200 to 600 ms relative to each R-peak in this period. R-peaks that were part of an R-R interval of <600 ms were excluded. Baseline correction was performed using the −200 to −50 ms window relative to the R-peak, to exclude the ascending arm of the residual R-peak artifact from the baseline window. Since we had no a-priori hypothesis regarding the relevant sensors for HEPs, we conducted a scalp-wide explorative analysis with spatio-temporal cluster-based permutation tests. Prior to statistical testing, surrogate heartbeat correction was applied to correct for the non-heartbeat-locked activity that might confound the genuinely heartbeat-locked effects ^51^. Specifically, random R-peak timings were assigned to each trial (n = 100 times) within the same pre-stimulus window, and the pseudo HEPs were extracted. The average of pseudo HEPs in each trial condition were subtracted from the corresponding real HEPs prior to statistical testing.

### Controlling for Cardiac Field Artifacts (CFA)

The same cardiac phase-specific ERP templates are already subtracted from Hit and Miss ERPs, but we also removed cardiac-phase-specific artifacts from stimulus evoked potentials prior to single-trial regression analyses with an approach adapted from Al et al. ^16^. Pseudo-random triggers were placed within the warning interval of each trial, as it represents a time period outside the stimulation window. Each pseudo-trigger was classified as systolic or diastolic, using the same cardiac phase categorization criteria applied to the true stimulus onsets. EEG data were then extracted from −200 to 500 ms around each pseudo-trigger and baseline-corrected. The resulting segments were averaged separately across systolic and diastolic pseudo-triggers to obtain cardiac-phase-specific artifact templates. The systolic and diastolic artifact templates were subtracted from the true systolic and diastolic ERPs, respectively.

In order to minimize the influence of CFA on HEP time courses, CFA-related ICs were further removed for specifically HEP analyses, as per Buot et al. ^68^. Specifically, all ICs remaining after artifact rejection, together with the preprocessed ECG signal, were epoched from −0.2 to +0.3 s with respect to the ECG R-peaks. Then, Pairwise Phase Consistency (PPC) was computed between each epoched IC and the ECG. ICs with a PPC value more than three standard deviations (SDs) above the mean PPC across all remaining ICs were removed. The procedure was repeated iteratively until no IC exceeded the three-standard-deviation criterion.

### Pupil Control Dataset

Since pupillometry measurements were not available in the current study, we used a previously recorded dataset at the University Medical Center Göttingen to assess the role of pupil size in mediating the effect of heart rate on specifically visual detection (see **Results**). More details on this dataset and the mediation analysis are included in the **Supplementary Methods.**

## Data availability

Source data are provided with this paper. Raw data may be provided upon request.

## Acknowledgements

This work was supported by the German Research Foundation GRK2824 “Heart and Brain Diseases” (to E.K., C.M.S., and M.W.), and by the Max Planck Society (to E.K., L.E., B.Ç., and A.V.), including an MBB Young Scientist Award to E.K.. Additionally, CMS was supported by the German Research Foundation’s Emmy Noether program (SCHW1683/2-1). We thank Sandra Zurborg for her help in preparing the ethics application, Antonia Werner for her help in the data acquisition phase, and Nikolai Kapralov for his help on the software and hardware management in the laboratory.

## Author Contributions

E.K., L.E., and M.W. designed the project, E.K., L.E., and B.C. collected the data, E.K. analyzed the results, E.K. and M.W. prepared the original draft for the manuscript, and E.K., L.E., B.Ç., C.M.S., A.V., and M.W. reviewed and edited prior to submission. C.M.S, A.V., and M.W. acquired funding.

## Ethics Declarations

All procedures were approved by the ethics committee at the Medical Faculty of the University of Leipzig (ethics application number: 192/25-ek), and the study was conducted in accordance with the Declaration of Helsinki.

