## Supplementary Information for "Distinct cardiac influences on visual and somatosensory detection in humans"


#### Supplementary information contains:

Supplementary Methods

9 Supplementary Figures

7 Supplementary Tables

### Supplementary Methods

#### Pupil Control Dataset and Mediation Analysis

Our results led to the hypothesis that pupil size might be mediating the effect of heart rate on visual stimulus detection (see **Results – Heart Rate and ACD Show Modality-Specific Associations with Detection**). Since we did not record pupillometry in the current study, we used a previously recorded dataset (N=28) from a similar visual near-threshold stimulus detection task with both ECG and pupillometry [1]. That study included only a visual task with the same target stimulus. It was again displayed after similar ‘Fixation’ and ‘Warning’ phases in the trial sequence (2–2.7 s and 1.5–1.7 s for Fixation and Warning periods in that study, respectively), and participants were asked to respond for stimulus detection and decision confidence as in the current study. For more details on the dataset and the experiment, see Kingir et al. (2026) [1]. Pupil size was calculated for each trial in millimeters (mm) by averaging pupil diameter across the pre-stimulus period (Fixation and Warning phases), thereby avoiding the pronounced pupil dilation elicited by stimulus presentation. Trial-level heart rate (HR) was also calculated by using pre-stimulus interbeat intervals (IBIs). This approach was chosen to maximize the temporal overlap between the pupil size and HR measurements, whose trial-to-trial co-fluctuations were investigated.

Trial-to-trial co-fluctuations between pupil size and HR were assessed by comparing mean pupil size between trials with low and high HR (within-participant median split), and by calculating within-participant Pearson correlation coefficients, which were Fisher-z-transformed and tested at the group level. Additionally, these associations were examined using mixed-effects regression models controlling for trial-level stimulus contrast (**Supplementary Figure 8** and **Supplementary Table 5**). To assess the significance of the indirect effect of variable $X$ (heart rate) on $Y$ (visual stimulus detection), mediated by variable $M$ (pupil size), we employed these mixed-effects models with the following formulae for a statistical mediation analysis, adapted from Krull & MacKinnon (2001) [2]:

**Supplementary Eq. 1. (total effect model)** $\boldsymbol{Y} \sim \beta_c * X + (1 \mid Subj)$

**Supplementary Eq. 2. (mediator model)** $\boldsymbol{M} \sim \beta_a * X + (1 \mid Subj)$

**Supplementary Eq. 3. (outcome model)** $\boldsymbol{Y} \sim \beta_b * M + \beta_c' * X + (1 \mid Subj)$

The indirect effect (mediation effect) was estimated as the product of the coefficients ($\beta_a * \beta_b$), with statistical inference based on a first-order delta-method approximation and participant-level cluster bootstrap (n=2000). Stimulus contrast was included as a co-variate in each model because the trial-by-trial contrast was not fully stable in the corresponding experiment [1]. In each bootstrap iteration, participants were randomly sampled with replacement while retaining all their trial-level observations, thereby preserving the hierarchical structure of the data (two-tailed $\alpha = 0.05$).

### Supplementary Figures

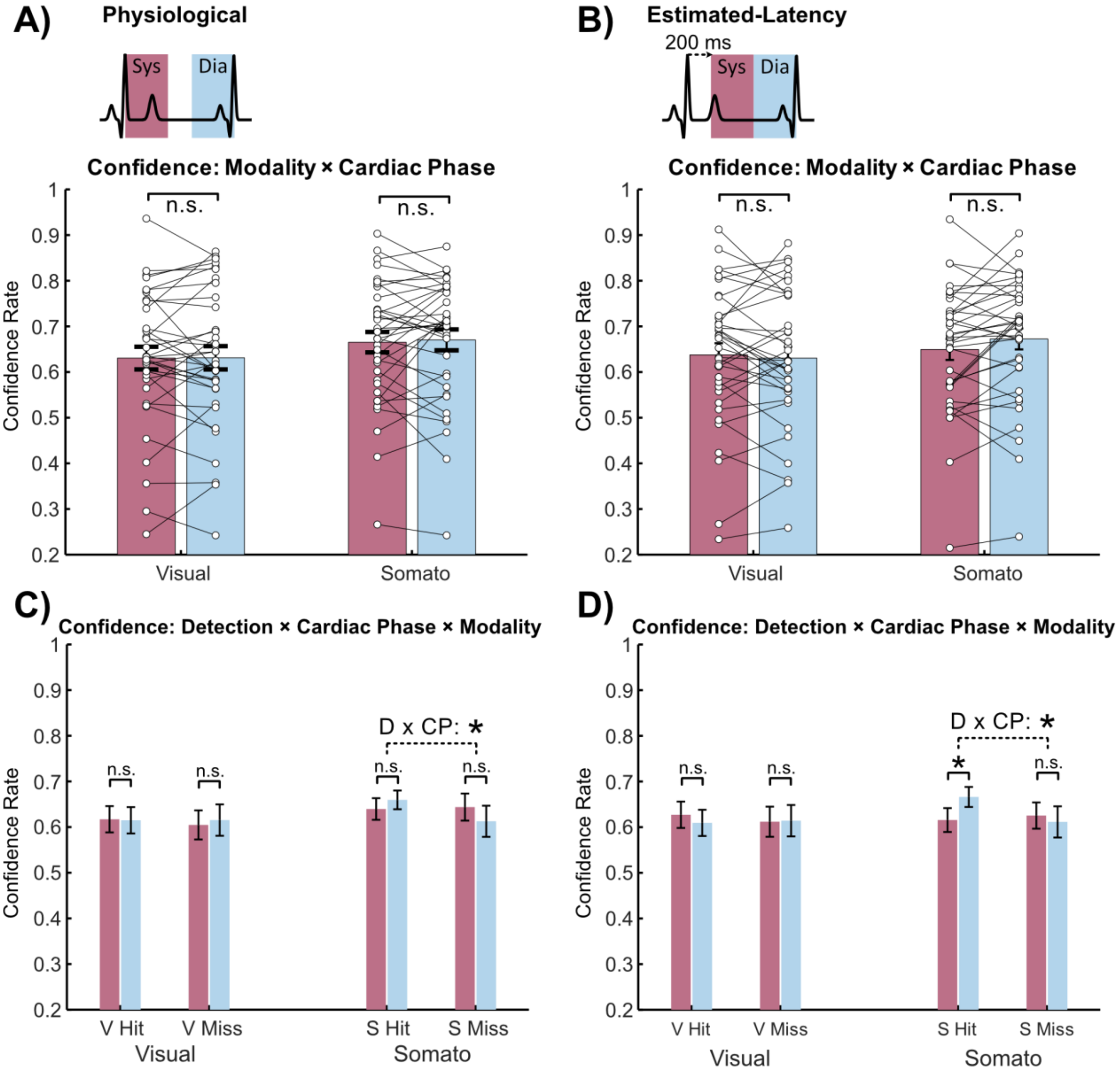



**Supplementary Figure 1: Cardiac phase influences decision confidence only in interaction with stimulus detection.** **A)** Confidence level was not significantly affected by cardiac phase category in either the visual ($t(35)=-0.049$, $pFDR=0.961$, $d_z=-0.008$, $BF_{10}=0.179$) or the somatosensory modality ($t(35)=-0.401$, $pFDR=0.961$, $d_z=-0.067$, $BF_{10}=0.193$) with the Physiological approach. **B)** Similarly, confidence level was not significantly affected by cardiac phase category in either the visual ($t(35)=0.565$, $pFDR=0.575$, $d_z=0.094$, $BF_{10}=0.208$) or the somatosensory modality ($t(35)=-1.90$, $pFDR=0.130$, $d_z=-0.317$, $BF_{10}=0.903$) with the Estimated-Latency approach. **C)** Three-way repeated-measures ANOVA analysis on decision confidence revealed a significant three-way interaction between sensory modality, stimulus detection, and cardiac phase category with the Physiological approach ($F(1,35)=4.22$, $p=0.047$, $\eta_p^2=0.108$). Two-way interaction between stimulus detection and cardiac phase was significant in the somatosensory modality ($F(1,35)=5.58$, $p=0.024$, $\eta_p^2=0.137$; dashed lines: D x CP). **D)** The same three-way interaction on decision confidence was also found with cardiac phases categorized according to the Estimated-Latency approach ($F(1,35)=6.21$, $p=0.018$, $\eta_p^2=0.151$). Similarly, the interaction between stimulus detection and cardiac phase was significant only in the somatosensory modality ($F(1,35)=6.94$, $p=0.012$, $\eta_p^2=0.165$; dashed lines: D x CP), with significantly higher confidence rates in diastolic Hit vs. systolic Hit trials ($t(35)=-2.71$, $pFDR=0.040$, $d_z=-0.453$, $BF_{10}=4.19$). Error bars denote mean ± SEM (n.s.: $p>0.05$, *: $p<0.05$).

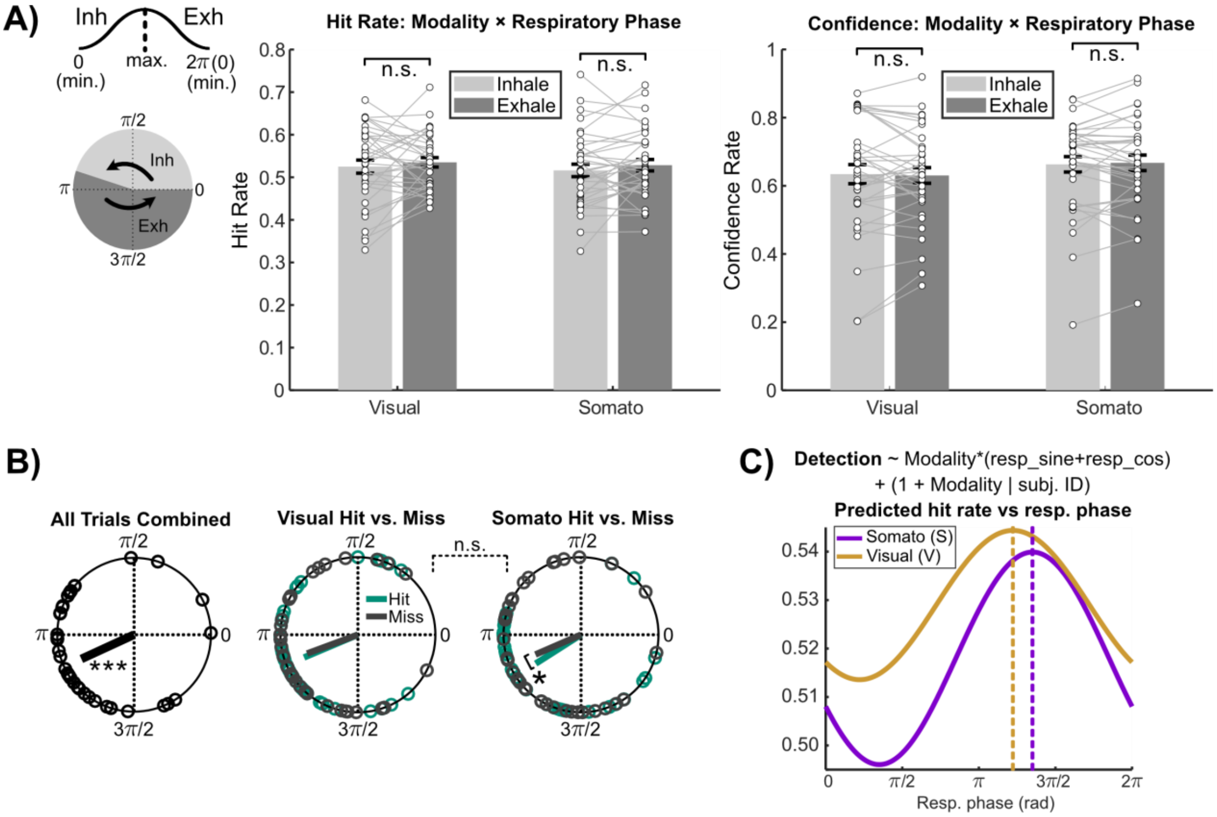


**Supplementary Figure 2: Respiratory phase at stimulus onset is strongly aligned to early exhalation, with similar preferred respiratory phases for stimulus detection in both modalities. A)** Respiratory phase category (inhalation or exhalation) did not significantly influence hit rates in the visual ($t(35)=-0.755$, $pFDR=0.455$, $d_z=-0.126$, $BF_{10}=0.233$) or somatosensory modality ($t(35)=-1.17$, $pFDR=0.455$, $d_z=-0.196$, $BF_{10}=0.337$; left), nor confidence levels in either the visual ($t(35)=0.318$, $pFDR=0.752$, $d_z=0.053$, $BF_{10}=0.188$) or somatosensory modality ($t(35)=-0.433$, $pFDR=0.752$, $d_z=-0.072$, $BF_{10}=0.195$; right). Error bars denote mean ± SEM. The circular panel (left-most inset) illustrates the group-level average of inhale-to-exhale ratio (0.86 ± 0.18 (mean ± SD)). **B)** Respiratory phases at stimulus onset significantly clustered around early exhalation (mean=204.9 deg, $N=36$, $z=20.12$, $R=0.748$, $p<0.001$; left). Preferred respiratory phase vectors in Hit vs. Miss trials differed significantly in the somatosensory ($T^2=10.20$, $F(2,34)=4.96$, $p=0.013$, $\eta_p^2=0.226$), but not the visual modality ($T^2=3.90$, $F(2,34)=1.89$, $p=0.166$, $\eta_p^2=0.100$), without a significant Detection * Modality interaction ($T^2=0.899$, $F(2,34)=0.437$, $p=0.650$, $\eta_p^2=0.025$; dashed lines). **C)** Binomial GLMEMs revealed a significant association between respiratory sine and stimulus detection ($\beta=-0.059$, $SE=0.023$, $tStat=-2.53$, $p=0.011$, 95% CI=[−0.105, −0.013]), without a significant interaction with modality ($\beta=0.038$, $SE=0.046$, $tStat=0.829$, $p=0.407$, 95% CI=[−0.053, 0.130]). Dashed vertical lines correspond to the estimated respiratory phases with the highest hit rates. To test whether stronger respiratory phase alignment at stimulus onset was associated with greater respiratory phase modulation of detection, we extended the GLMEM to include alignment strength and its interactions with respiratory phase components and sensory modality. Sine * alignment interaction was not significant ($\beta=-0.042$, $p=0.089$), showing that the observed respiratory phase effect was robust to adjustment for alignment strength. To assess robustness to unequal phase sampling, we further equalized trial numbers across eight respiratory phase bins separately within each participant and modality and refitted the original GLMEM over 1000 random downsampling iterations. The sine coefficient was attenuated (mean $\beta=-0.034$, empirical 95% resampling interval [−0.072, 0.005]) but remained negative in 95.6% of iterations. The loss of statistical significance ($p_{perm}=0.285$) may reflect both sensitivity to phase sampling and reduced statistical power. (n.s.: $p>0.05$, *: $p<0.05$, **: $p<0.01$, ***: $p<0.001$).

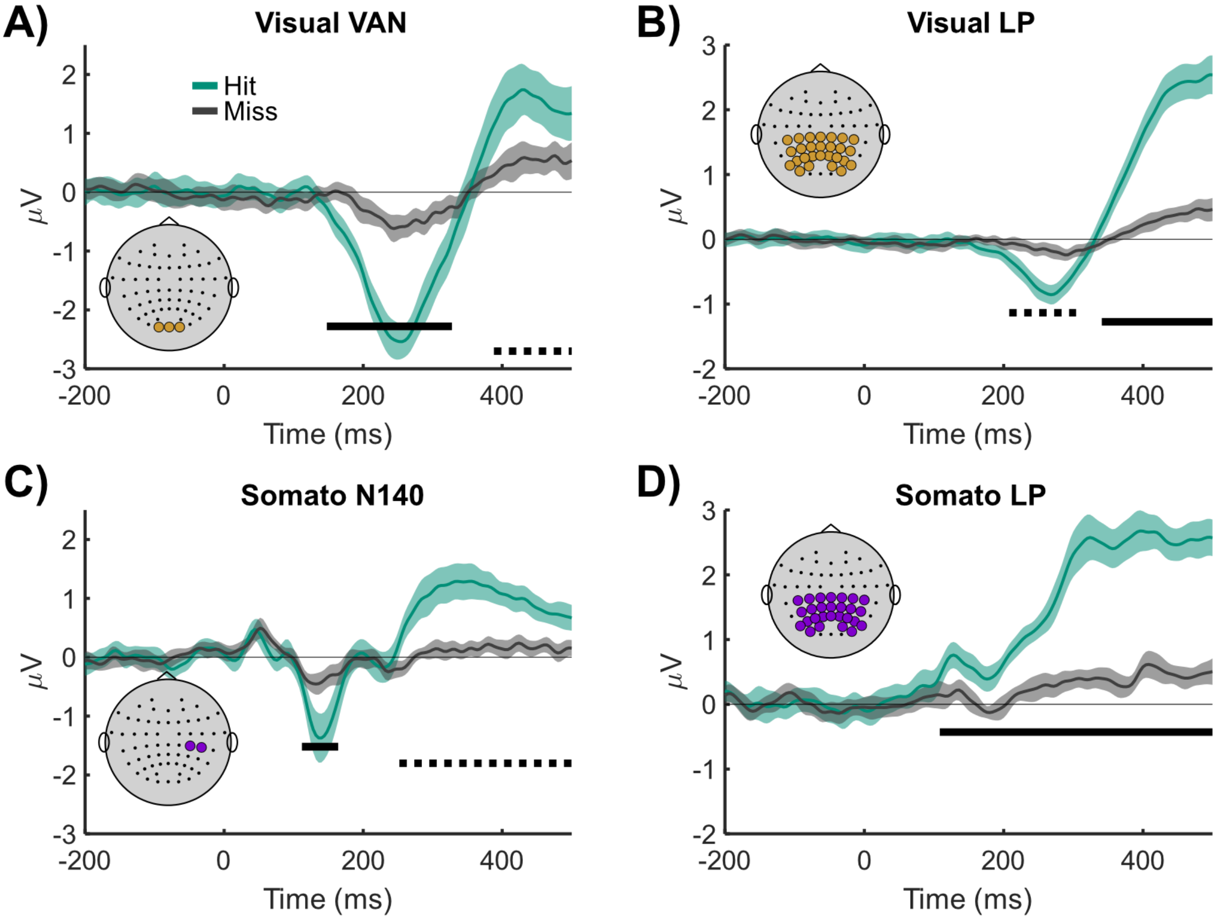



**Supplementary Figure 3: Time-courses of ERP components from the pre-selected electrode clusters, demonstrating detection-related differences. A)** Visual evoked potentials averaged across O1, Oz, and O2 electrodes (denoted as yellow circles on the topoplot) in Hit vs. Miss trials. Solid thick black line denotes the time window of VAN (152–328 ms) with significant difference between Hit vs. Miss trials. Dashed line denotes another time window of significant difference between Hit and Miss trials, likely corresponding to a “spillover” Late Positivity (LP) component. **B)** Visual evoked potentials averaged across all central, centroparietal, parietal, and parieto-occipital electrodes (denoted as yellow circles on the topoplot) in Hit vs. Miss trials. Solid black line denotes the time window of the LP component (340–500 ms). Dashed line denotes the other significant time window, this time likely a “spillover” from the occipital channels with the strongest VAN component. **C)** Somatosensory evoked potentials averaged across the right central C4 and C6 electrodes (purple circles on the topoplot). Solid black line denotes the time window of the N140 component with significant Hit vs. Miss ERP difference (116–164 ms). Dashed line denotes the LP component in these two electrodes. **D)** Somatosensory evoked potentials averaged across all central, centroparietal, parietal, and parieto-occipital electrodes (purple circles on the topoplot). Solid black line denotes the time window of significant difference (112–500 ms). All statistical results are obtained from cluster-based permutation tests (alpha threshold for cluster forming: 0.05, cluster-level significance threshold: 0.025). Shaded areas denote 95% confidence intervals calculated after within-participant mean-centering across time. All time courses are centered at stimulus onset (time = 0 ms).

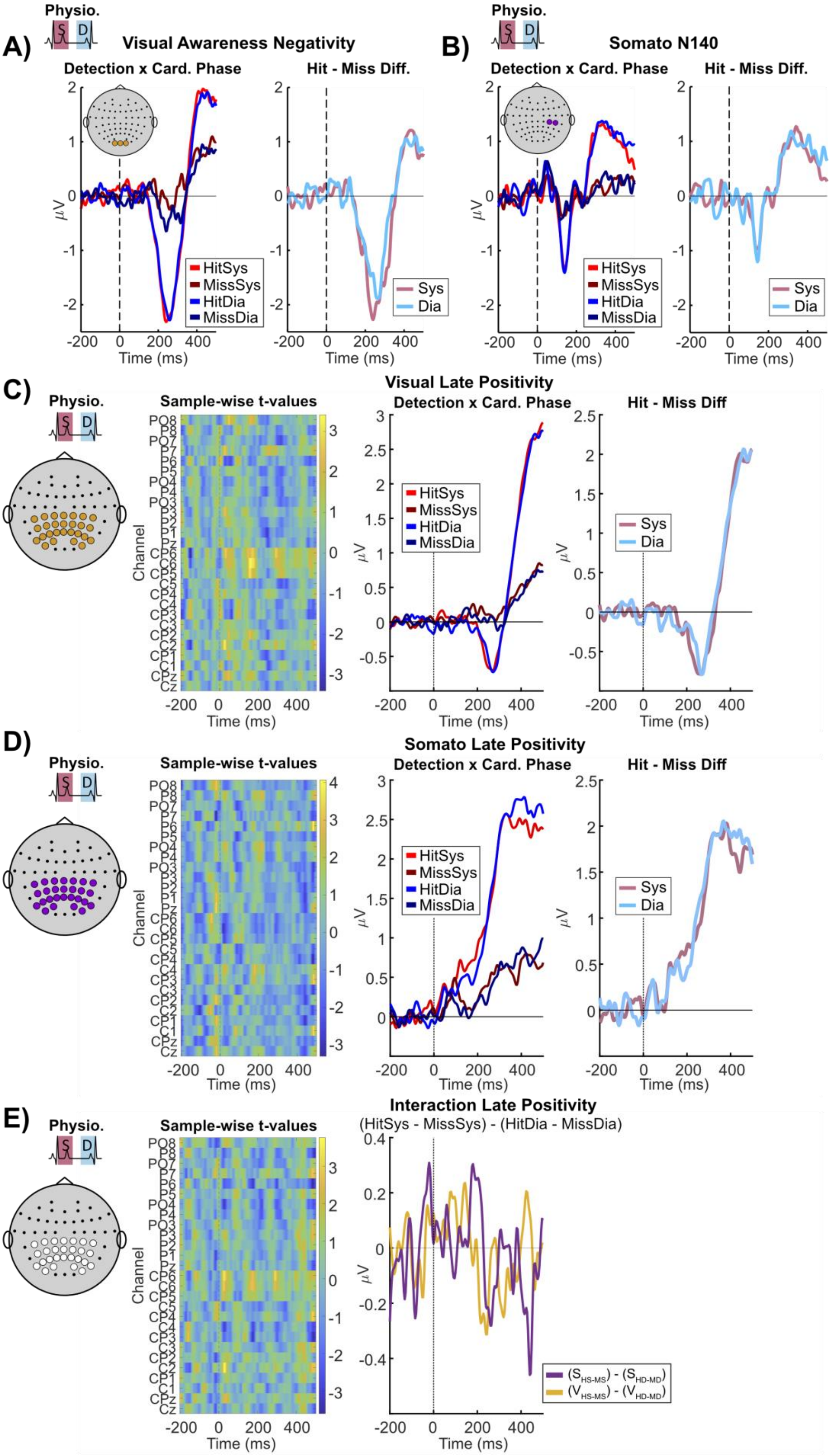


**Supplementary Figure 4: Cardiac phase defined by the Physiological approach does not influence neural correlates of stimulus detection. A)** Influence of Physiological cardiac phase bins on the early Visual Awareness

Negativity (VAN) component of visual stimulus detection, **B)** and on the early N140 component of somatosensory stimulus detection. All statistical results are obtained from temporal cluster-based permutation tests (all cluster-level p-values > 0.05). Average ERP amplitudes from the time windows with significant Hit vs. Miss differences (see **Supplementary Figure 3A, C**) revealed no differences between systole and diastole (visual: $t(35)=-1.37$, $p=0.181$, $d_z=-0.228$, $BF_{10}=0.420$; somatosensory: $t(35)=0.187$, $p=0.853$, $d_z=0.031$, $BF_{10}=0.182$). **C)** Influence of Physiological cardiac phase bins on the Late Positivity (LP) component in the visual modality. **D)** Same as in **C)** but in the somatosensory modality. ERP time-courses on the middle and right panels are obtained from the average of all electrodes in the centroparietal cluster on the left. Average ERP amplitudes from the time windows with significant Hit vs. Miss differences (340–500 ms for the visual, and 112–500 ms for the somatosensory LP; see **Supplementary Figure 3B, D**) also revealed no significant Physiological approach-based systole vs. diastole differences in the visual ($t(35)=-0.091$, $p=0.928$, $d_z=-0.015$, $BF_{10}=0.180$) or somatosensory ($t(35)=-0.300$, $p=0.766$, $d_z=-0.050$, $BF_{10}=0.187$) modality. **E)** Three-way interaction analysis between cardiac phase bin, stimulus detection, and sensory modality on the ERP amplitude from the centroparietal LP cluster, common to visual (V) and somatosensory (S) modalities (HS: Hit-systole, MS: Miss-systole, HD: Hit-diastole, MD: Miss-diastole). All statistical results are obtained from spatiotemporal cluster-based permutation tests (all cluster-level p-values > 0.05). All time courses are centered at stimulus onset (time = 0 ms).

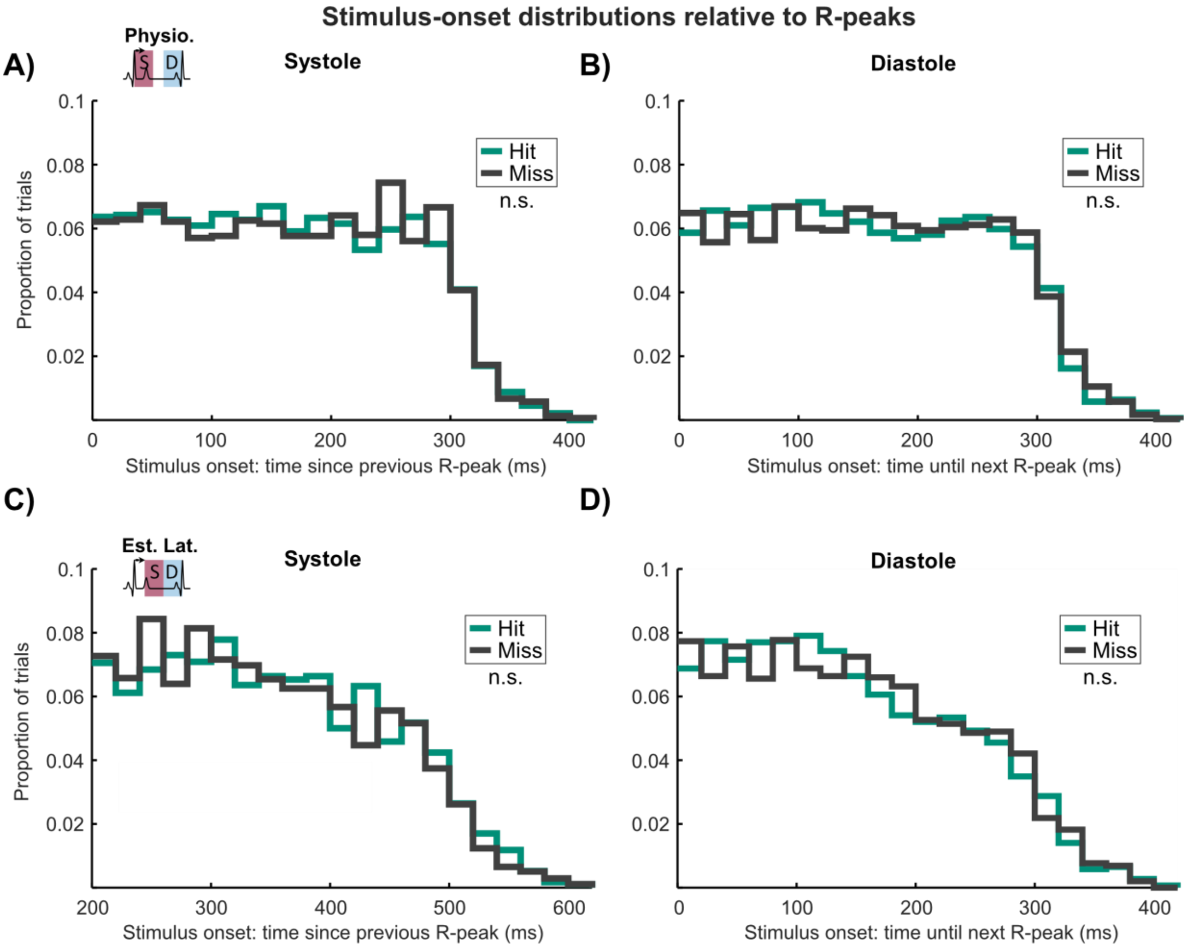


**Supplementary Figure 5: Cardiac timing distributions do not differ significantly between Hit vs. Miss trials for both systolic and diastolic trials, supporting comparable cardiac artifact contributions to Hit and Miss trials. A)** Group-level distributions for stimulus onset timing in the cardiac cycle, pooled across modalities, are statistically not different for Physiological approach-based systolic ($N_{\text{Hit trials}}$: 3300, $N_{\text{Miss trials}}$: 3121, $D=0.026$, $p=0.215$), **B)** and diastolic trials ($N_{\text{Hit trials}}$: 3460, $N_{\text{Miss trials}}$: 2945, $D=0.024$, $p=0.291$). **C)** and **D)** display the same analyses for Estimated-Latency-based systole ($N_{\text{Hit trials}}$: 2878, $N_{\text{Miss trials}}$: 2752, $D=0.028$, $p=0.221$) and diastole ($N_{\text{Hit trials}}$: 2922, $N_{\text{Miss trials}}$: 2470, $D=0.029$, $p=0.214$), respectively. Difference between the Hit vs. Miss distributions are tested by two-sample Kolmogorov–Smirnov tests for both cardiac phase bins (n.s.: $p>0.05$).

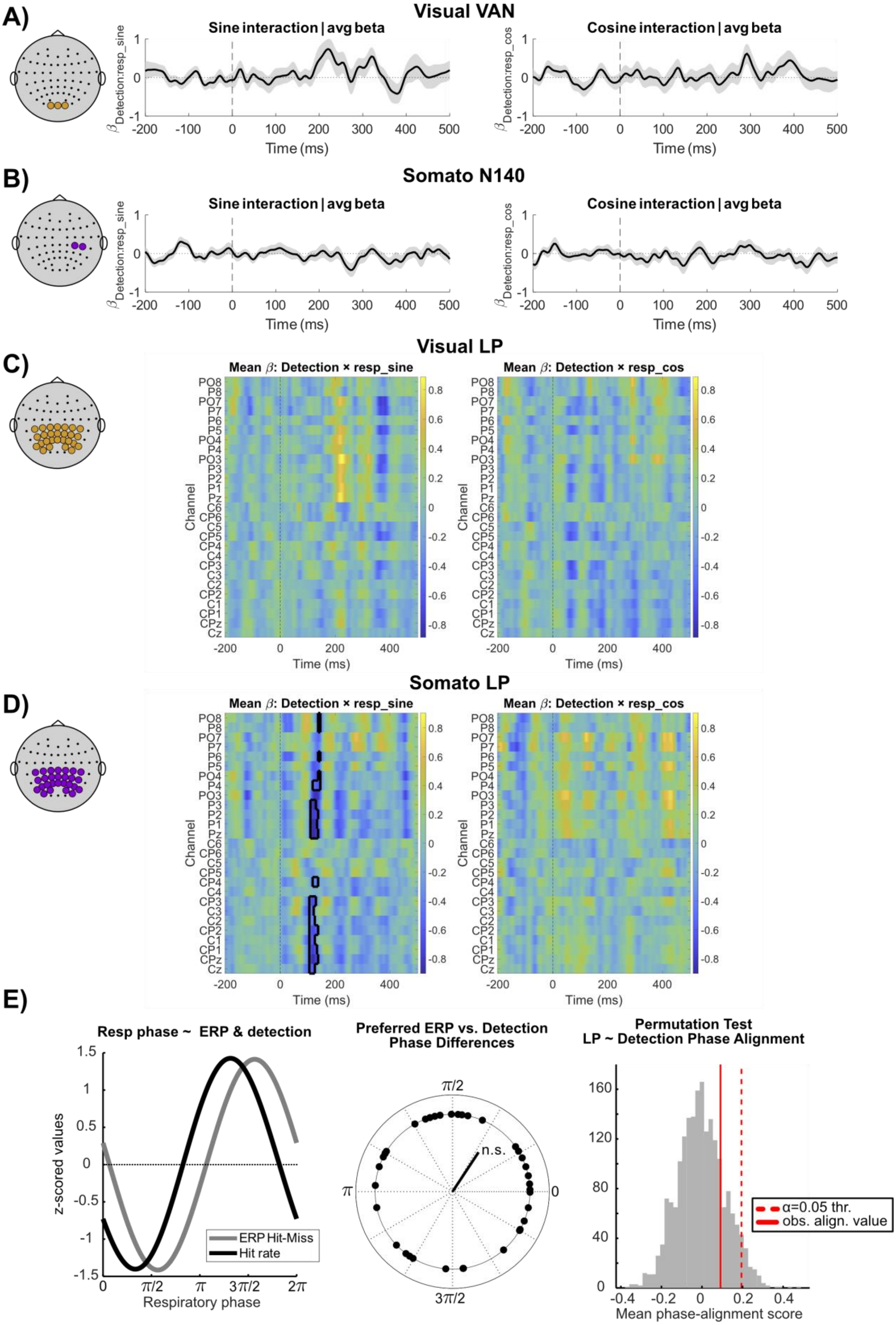



**Supplementary Figure 6: Respiratory phase only modulates an early somatosensory ERP component at the centroparietal ROI for LP, but this modulation is not significantly aligned with its influence on stimulus detection. A)** Time courses of the regression coefficients (β) corresponding to the Detection * Respiratory sine (left) and Detection * Respiratory cosine (right) interactions, averaged across the pre-selected electrodes (yellow electrodes on the topoplot) for the Visual Awareness Negativity (VAN) component. **B)** Same as **A)**, but for the pre-selected electrodes (purple electrodes on the topoplot) for the somatosensory N140 component. Shaded areas denote ±1 between-participant SEM. Statistical results were obtained from temporal cluster-based permutation tests (all cluster-level $p>0.05$). **C)** Regression coefficients for the Detection * Respiratory Phase interaction on the electrode ROI for visual and **D)** somatosensory LP. Heatmaps show the interaction coefficients of stimulus detection with the sine and cosine components of respiratory phase (left and right panels, respectively). Electrode ROIs are shown as yellow (visual) and purple (somatosensory) electrodes on the corresponding topoplots. Black outlines denote the significant negative spatiotemporal cluster identified for the Detection * Respiratory sine interaction in the somatosensory modality (108–144 ms; cluster-level $p=0.024$). All time courses are centered at stimulus onset. **E)** Z-scored group-level modulation curves for the Hit–Miss ERP amplitude difference (gray; obtained from the average of the significant cluster in panel **D**) and hit rate (black) as a function of respiratory phase (left). Participant-level angular differences between the preferred respiratory phases of the two modulations (middle). Each dot represents one participant, and the black vector indicates the mean resultant direction. Phase differences were not significantly aligned toward 0° (circular V-test: $V=3.292$, $p=0.219$, $N=36$) and were uniformly distributed (Circular Rayleigh’s test; $R=0.166$, $z=0.990$, $p=0.374$). Null distribution of the mean phase-alignment score obtained from 2000 random rotations of participant-level ERP preferred phases (right). The solid and dashed red lines indicate the observed mean phase-alignment score and the one-sided significance threshold ($\alpha=0.05$), respectively. (All cluster-forming alpha thresholds: 0.05; cluster-level significance thresholds: 0.025).

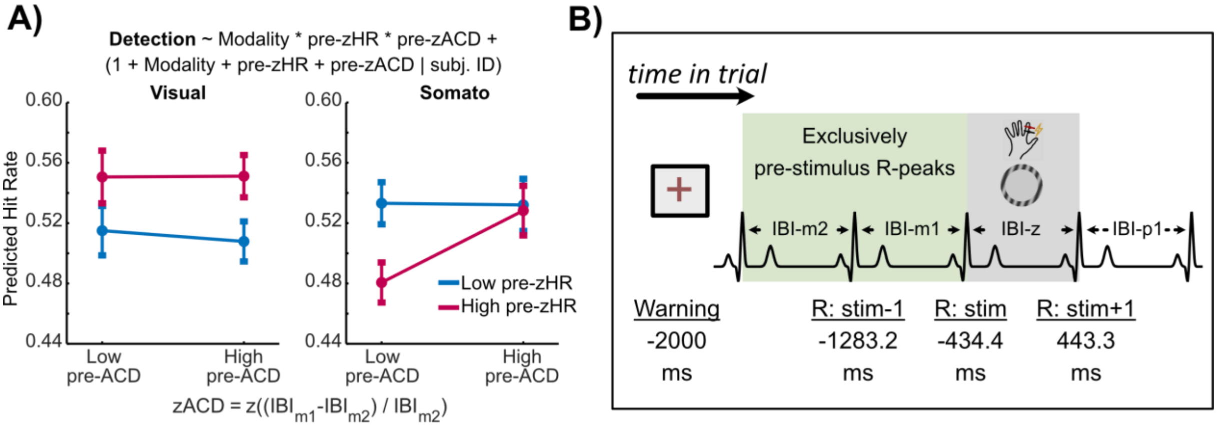


**Supplementary Figure 7: Influence of anticipatory cardiac deceleration and heart rate on stimulus detection, derived from strictly pre-stimulus interbeat intervals. A)** GLMEM predictions of detection probability as a function of z-scored Anticipatory Cardiac Deceleration (zACD), heart rate (zHR), modality, and their interactions (model formula above the panel), while using strictly pre-stimulus IBIs (only IBI-m2 and IBI-m1) to compute zACD and zHR values per trial (see **Supplementary Table 4** for detailed statistics). Error bars denote Cousineau–Morey corrected within-subject 95% CI. **B)** Illustrative panel showing the group-level averaged timings of the two latest pre-stimulus R-peaks and the first post-stimulus R-peak. The panel shows that excluding the peri-stimulus cardiac cycle from the anticipation-related analyses means that the last included cardiac cycle (IBI-m1) starts within the first half of the anticipatory (‘Warning’) window, while the 434.4 ms (~21.7%) closest to the stimulus onset is completely excluded.

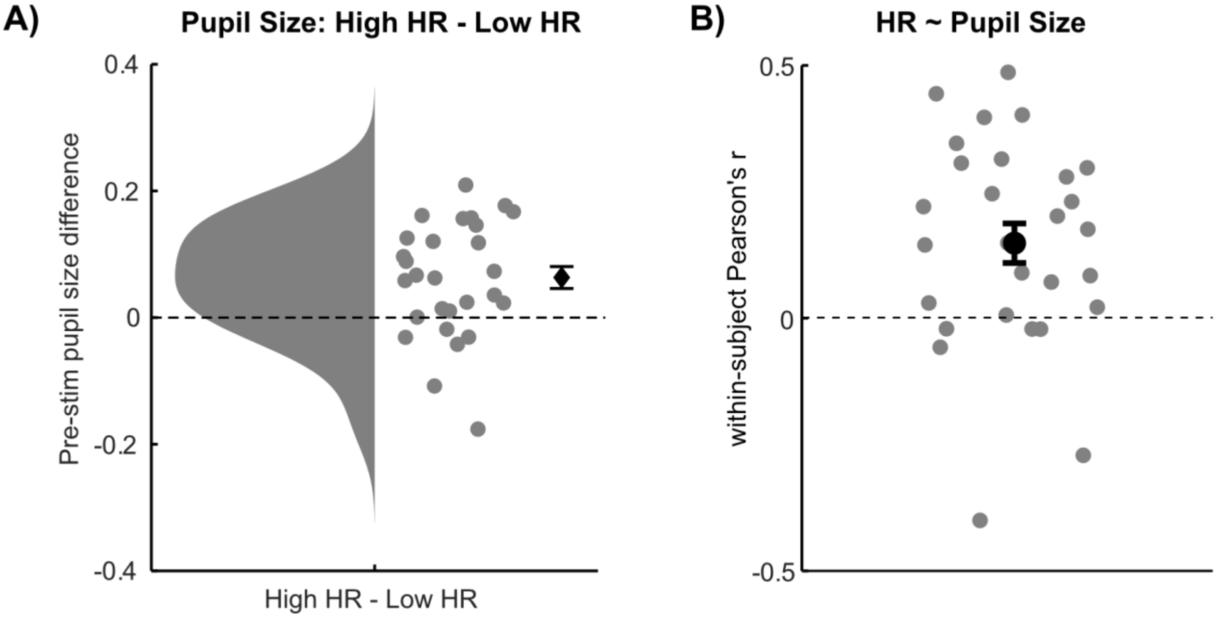


**Supplementary Figure 8: Trial-by-trial heart rate and pupil size co-fluctuate in the Pupil Control Dataset. A)** Pupil size was larger in trials with above-median Heart Rate (High HR), with respect to below-median (Low) HR ($t(27)=3.66$, $p=0.001$, $d_z=0.692$, $BF_{10}=31.68$). **B)** One-sample t-test on participant-level Fisher-transformed correlations revealed significantly positive correlation at the group-level ($r_{avg}=0.153$; $t(27)=3.75$, $p<0.001$, $d_z=0.708$). Error bars represent mean ± SEM.

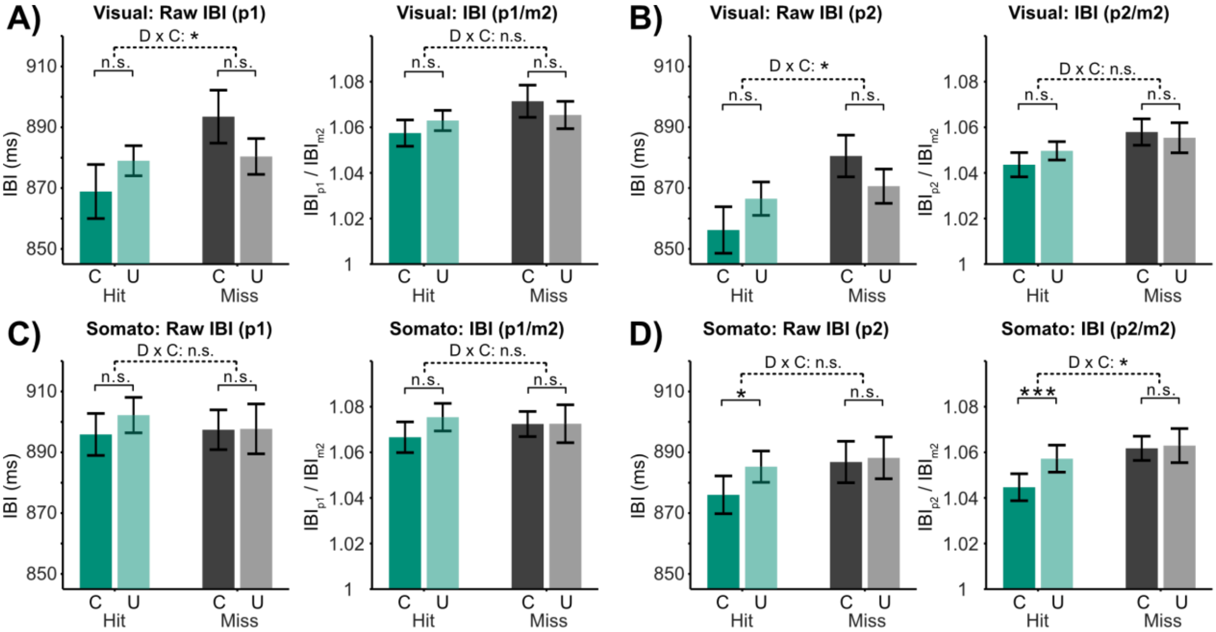


**Supplementary Figure 9: Two post-stimulus IBIs in raw and relative (to IBI-m2) units, separated according to detection and confidence conditions.** **A)** The first post-stimulus IBI (p1) in raw units (left) and relative to IBI-m2 (right) in the visual modality. **B)** The second post-stimulus IBI (p2) in raw units (left) and relative to IBI-m2 (right) in the visual modality. **C-D)** Same as **A** and **B**, but in the somatosensory modality (C: confident, U: unconfident). D x C (Detection * Confidence) statistics above the dashed lines represent the results of two-way repeated measures ANOVA tests on the interaction effect between detection and confidence on the corresponding cardiac parameter (full statistics are shown in **Supplementary Table 6**). One participant lacked confident visual Miss trials ($N = 35$ for this analysis). Error bars correspond to Cousineau–Morey-corrected within-subject 95% CIs. Statistical significance results corresponding to both the omnibus tests (two-way ANOVAs) and the post-hoc t-tests between the confident and unconfident conditions within Hit and Miss trials are obtained after Benjamini-Hochberg correction for all tests at each heartbeat position. (n.s.: $p>0.05$, *: $p<0.05$, **: $p<0.01$, ***: $p<0.001$).

### Supplementary Tables

**Supplementary Table 1: Mean number and between-subject standard deviation (SD) of False Alarms (FA), and the number of subjects with zero FA in each sensory modality and cardiac phase category, according to the Physiological (physio.) and Estimated-Latency (E.L.) approaches.**

| | **Mean FA** | | **SD FA** | | **# subjects with zero FA** | |
|---|---|---|---|---|---|---|
| | **Physio.** | **E.L.** | **Physio.** | **E.L.** | **Physio.** | **E.L.** |
| **Visual-Systole** | 1.53 | 1.58 | 1.32 | 1.79 | 10 | 12 |
| **Visual-Diastole** | 1.33 | 1.33 | 1.57 | 1.57 | 14 | 14 |
| **Somato-Systole** | 1.44 | 1.39 | 1.73 | 1.66 | 15 | 14 |
| **Somato-Diastole** | 1.17 | 1.17 | 1.66 | 1.66 | 18 | 18 |
| **Average** | **1.37** | **1.37** | **1.57** | **1.67** | **14.25** | **14.50** |

**Supplementary Table 2: Group-level mean and between-subject standard deviation (SD) of the number of false alarm trials, sensitivity ($d'$), and criterion ($c$) in visual and somatosensory modalities.** Sensitivity ($d'$) and criterion ($c$) were calculated as $d' = Z(H) - Z(FA)$ and $c = -0.5[Z(H) + Z(FA)]$, respectively, where $Z$ denotes the inverse cumulative distribution function of the standard normal distribution, and $H$ and $FA$ denote the hit and false alarm rates, respectively. Log-linear correction method was applied due to the presence of participants with zero false alarm counts [3]. The Wilcoxon signed-rank tests show that the number of false alarm trials, overall $d'$, and $c$ did not differ significantly between the visual and somatosensory trials, supporting comparable detection behavior in the two modalities.

| | Visual (V) | Somato (S) | V vs. S: Wilcoxon Signed-Rank Test |
|---|---|---|---|
| **# of False Alarms<br>(Mean ± SD)** | 3.81 **±** 3.21 | 3.56 ± 3.72 | $N=36$, $r=0.081$, $p=0.694$ |
| **$d'$<br>(Mean ± SD)** | 1.69 ± 0.496 | 1.73 ± 0.545 | $N=36$, $r=-0.075$, $p=0.694$ |
| **$c$<br>(Mean ± SD)** | 0.765 ± 0.248 | 0.817 ± 0.277 | $N=36$, $r=-0.189$, $p=0.322$ |

**Supplementary Table 3: Generalized linear mixed-effects model examining the main and interaction effects of within-subject z-scored ACD (*after removing the linear cardiac phase-dependent variation in zACD values*), HR, and sensory modality on stimulus detection.** The dependent variable was stimulus detection (Hit = 1; Miss = 0). Modality was effect-coded (somatosensory = −0.5; visual = +0.5). Main effects were computed while keeping the effect code for modality at zero. Participant-specific random intercepts and random slopes for modality, zACD, and zHR were included.

| **Formula: Detection ~** Modality * zACD * zHR + (1 + Modality + zACD + zHR \| Subj. ID) | | | | | |
| --- | --- | --- | --- | --- | --- |
| **Predictor** | **β** | **SE** | **tStat** | **p** | **95% CI** |
| zHR | 0.064 | 0.042 | 1.50 | 0.134 | [−0.019, 0.147] |
| zACD **(residuals)** | 0.059 | 0.017 | 3.40 | <0.001 | [0.025, 0.094] |
| Modality | 0.042 | 0.057 | 0.737 | 0.461 | [−0.070, 0.155] |
| zHR * zACD | 0.048 | 0.018 | 2.62 | 0.009 | [0.012, 0.084] |
| zHR * Modality | 0.177 | 0.039 | 4.51 | <0.001 | [0.100, 0.254] |
| zACD * Modality | −0.077 | 0.033 | −2.33 | 0.020 | [−0.143, −0.012] |
| zHR * zACD * Modality | −0.099 | 0.036 | −2.72 | 0.006 | [−0.170, −0.028] |

β: beta coefficient, SE: standard error, tStat: t-statistic, CI: confidence interval

**Supplementary Table 4: Generalized linear mixed-effects model examining the main and interaction effects of within-subject z-scored ACD, HR, and sensory modality on stimulus detection while using only the two pre-stimulus cardiac cycles (IBI-m1 and IBI-m2) to calculate zACD and zHR values.** The dependent variable was stimulus detection (Hit = 1; Miss = 0). Modality was effect-coded (somatosensory = −0.5; visual = +0.5). Main effects were computed while keeping the effect code for modality at zero. Participant-specific random intercepts and random slopes for modality, zACD, and zHR were included.

| **Formula: Detection ~** Modality * zACD * zHR + (1 + Modality + zACD + zHR \| Subj. ID) | | | | | |
|---|---|---|---|---|---|
| **Predictor** | **β** | **SE** | **tStat** | **p** | **95% CI** |
| pre-zHR | 0.011 | 0.029 | 0.400 | 0.689 | [−0.044, 0.067] |
| pre-zACD | 0.020 | 0.017 | 1.17 | 0.244 | [−0.014, 0.053] |
| Modality | 0.051 | 0.057 | 0.891 | 0.373 | [−0.061, 0.162] |
| pre-zHR * pre-zACD | 0.028 | 0.013 | 2.22 | 0.027 | [0.003, 0.053] |
| pre-zHR * Modality | 0.136 | 0.033 | 4.15 | <0.001 | [0.072, 0.200] |
| pre-zACD * Modality | −0.053 | 0.033 | −1.63 | 0.103 | [−0.117, 0.011] |
| pre-zHR * pre-zACD * Modality | −0.041 | 0.025 | −1.63 | 0.102 | [−0.090, 0.008] |

β: beta coefficient, SE: standard error, tStat: t-statistic, CI: confidence interval

**Supplementary Table 5: Mixed-effects models used for the mediation analysis on the indirect effect of within-subject z-scored heart rate (zHR) on visual stimulus detection, mediated by within-subject pupil size fluctuations (zPupil).** Data for this table are obtained from Pupil Control Dataset (N=28) that we specifically employed for this analysis. Within-subject z-scored stimulus contrast (zStimContrast) was added as a fixed predictor for all models as a control, because the stimulus contrast was adapted trial-by-trial with a staircase protocol in the corresponding experiment [1].

<table>
<tr><td colspan="6">Formula: Detection ~ 1 + zHR + zStimContrast + (1 | Subj. ID)</td></tr>
<tr><th>Predictor</th><th>Beta (β)</th><th>Standard Error (SE)</th><th>t-statistic</th><th>p-value</th><th>95% CI</th></tr>
<tr><td>zHR</td><td>0.066 (c)</td><td>0.022</td><td>3.04</td><td>0.002</td><td>[0.023, 0.108]</td></tr>
<tr><td>zStimContrast</td><td>0.563</td><td>0.024</td><td>23.86</td><td><0.001</td><td>[0.517, 0.610]</td></tr>
<tr><td colspan="6">Formula: zPupil ~ 1 + zHR + zStimContrast + (1 | Subj. ID)</td></tr>
<tr><th>Predictor</th><th>Beta (β)</th><th>Standard Error (SE)</th><th>t-statistic</th><th>p-value</th><th>95% CI</th></tr>
<tr><td>zHR</td><td>0.155 (a)</td><td>0.010</td><td>15.38</td><td><0.001</td><td>[0.135, 0.175]</td></tr>
<tr><td>zStimContrast</td><td>−0.077</td><td>0.010</td><td>−7.68</td><td><0.001</td><td>[−0.097, −0.058]</td></tr>
<tr><td colspan="6">Formula: Detection ~ 1 + zHR + zPupil + zStimContrast + (1 | Subj. ID)</td></tr>
<tr><th>Predictor</th><th>Beta (β)</th><th>Standard Error (SE)</th><th>t-statistic</th><th>p-value</th><th>95% CI</th></tr>
<tr><td>zHR</td><td>0.049 (c')</td><td>0.022</td><td>2.22</td><td>0.026</td><td>[0.006, 0.091]</td></tr>
<tr><td>zPupil</td><td>0.107 (b)</td><td>0.022</td><td>4.85</td><td><0.001</td><td>[0.063, 0.150]</td></tr>
<tr><td>zStimContrast</td><td>0.573</td><td>0.024</td><td>24.13</td><td><0.001</td><td>[0.526, 0.619]</td></tr>
<tr><td colspan="6">Cluster-bootstrap indirect effect: a*b = 0.016, 95% CI = [0.006, 0.031], p = 0.004</td></tr>
</table>

Beta: fixed-effect coefficient estimates, CI: confidence interval; c: total effect without mediator, c’: direct effect after accounting for the mediator, a*b: indirect effect

**Supplementary Table 6:** Two-way repeated measures ANOVA tests for the influence of stimulus detection and confidence on raw and relative IBIs at the first two post-stimulus cardiac cycles (IBI-p1 and IBI-p2). Correction for multiple comparisons was performed with Benjamini-Hochberg method, with separate test families for all tests related to IBI-p1 and IBI-p2. One participant lacked confident visual Miss trials (N = 35 for this analysis).

| Outcome | Modality | Effect | df | F | $\eta_p^2$ | pFDR |
| --- | --- | --- | --- | --- | --- | --- |
| Raw IBI-p1 | Visual | Detection | 1,34 | 10.65 | 0.239 | **0.024** |
| Raw IBI-p1 | Visual | Confidence | 1,34 | 0.303 | 0.009 | 0.781 |
| Raw IBI-p1 | Visual | Detection x Confidence | 1,34 | 8.62 | 0.202 | **0.024** |
| IBI (p1/m2) | Visual | Detection | 1,34 | 9.00 | 0.209 | **0.024** |
| IBI (p1/m2) | Visual | Confidence | 1,34 | 0.007 | 0.000 | 0.935 |
| IBI (p1/m2) | Visual | Detection x Confidence | 1,34 | 4.68 | 0.121 | 0.113 |
| Raw IBI-p2 | Visual | Detection | 1,34 | 16.62 | 0.328 | **0.003** |
| Raw IBI-p2 | Visual | Confidence | 1,34 | 0.004 | 0.000 | 0.947 |
| Raw IBI-p2 | Visual | Detection x Confidence | 1,34 | 9.67 | 0.221 | **0.015** |
| IBI (p2/m2) | Visual | Detection | 1,34 | 13.03 | 0.277 | **0.006** |
| IBI (p2/m2) | Visual | Confidence | 1,34 | 0.338 | 0.010 | 0.616 |
| IBI (p2/m2) | Visual | Detection x Confidence | 1,34 | 3.85 | 0.102 | 0.099 |
| Raw IBI-p1 | Somato | Detection | 1,35 | 0.149 | 0.004 | 0.799 |
| Raw IBI-p1 | Somato | Confidence | 1,35 | 0.976 | 0.027 | 0.495 |
| Raw IBI-p1 | Somato | Detection x Confidence | 1,35 | 1.06 | 0.029 | 0.495 |
| IBI (p1/m2) | Somato | Detection | 1,35 | 0.119 | 0.003 | 0.799 |
| IBI (p1/m2) | Somato | Confidence | 1,35 | 2.35 | 0.063 | 0.269 |
| IBI (p1/m2) | Somato | Detection x Confidence | 1,35 | 2.78 | 0.073 | 0.251 |
| Raw IBI-p2 | Somato | Detection | 1,35 | 3.58 | 0.093 | 0.100 |
| Raw IBI-p2 | Somato | Confidence | 1,35 | 2.98 | 0.079 | 0.124 |
| Raw IBI-p2 | Somato | Detection x Confidence | 1,35 | 2.45 | 0.065 | 0.152 |
| IBI (p2/m2) | Somato | Detection | 1,35 | 7.59 | 0.178 | **0.022** |
| IBI (p2/m2) | Somato | Confidence | 1,35 | 6.46 | 0.156 | **0.031** |
| IBI (p2/m2) | Somato | Detection x Confidence | 1,35 | 8.87 | 0.202 | **0.016** |

**Supplementary Table 7: Number of excluded trials per subject due to the overlapping systole and diastole windows based on the ‘Physiological’ and ‘Estimated-Latency’ approaches.**

| | **Physiological** | | **Estimated-Latency** | |
| --- | --- | --- | --- | --- |
| **Subj. ID** | **Excluded Visual Trials** | **Excluded Somato Trials** | **Excluded Visual Trials** | **Excluded Somato Trials** |
| 1 | 0 | 0 | 46 | 38 |
| 2 | 0 | 0 | 8 | 3 |
| 3 | 0 | 0 | 5 | 6 |
| 4 | 0 | 0 | 10 | 8 |
| 5 | 0 | 0 | 8 | 12 |
| 6 | 1 | 0 | 53 | 51 |
| 8 | 0 | 0 | 4 | 3 |
| 9 | 0 | 0 | 23 | 24 |
| 10 | 0 | 0 | 8 | 2 |
| 11 | 0 | 0 | 8 | 3 |
| 12 | 0 | 0 | 0 | 0 |
| 13 | 0 | 0 | 54 | 39 |
| 14 | 0 | 0 | 2 | 4 |
| 15 | 0 | 0 | 0 | 0 |
| 16 | 0 | 0 | 14 | 9 |
| 17 | 0 | 0 | 62 | 46 |
| 18 | 1 | 0 | 11 | 8 |
| 19 | 0 | 0 | 4 | 3 |
| 20 | 0 | 0 | 41 | 41 |
| 21 | 0 | 0 | 6 | 6 |
| 22 | 0 | 0 | 0 | 0 |
| 23 | 16 | 19 | 109 | 113 |
| 24 | 0 | 0 | 2 | 0 |
| 25 | 0 | 0 | 19 | 12 |
| 26 | 1 | 0 | 20 | 10 |
| 27 | 0 | 0 | 1 | 3 |
| 28 | 0 | 0 | 1 | 0 |
| 29 | 0 | 0 | 9 | 4 |
| 30 | 0 | 0 | 2 | 0 |
| 31 | 0 | 0 | 0 | 1 |
| 32 | 0 | 0 | 38 | 32 |
| 33 | 2 | 0 | 71 | 55 |
| 34 | 0 | 0 | 4 | 9 |
| 35 | 0 | 0 | 0 | 1 |
| 36 | 0 | 0 | 40 | 34 |
| 37 | 0 | 0 | 11 | 10 |
| **Mean (SD)** | 0.58 (2.68) | 0.53 (3.17) | 19.28 (25.21) | 16.39 (23.41) |
